# Vascular strigolactone signalling reduces plant water loss by restricting hydraulic conductance of xylem vessels

**DOI:** 10.64898/2026.12.08.771910

**Authors:** Kiara Kaeufer, Antonio Aristides Pereira Gomes Filho, Alec S. Baird, Ann-Katrin Niedermayer, Mel Ludwig, Jiao Zhao, Michael T. Raissig, Thomas Greb

## Abstract

Plant water use depends both on stomatal transpiration at the leaf surface and on the hydraulic capacity of the vascular system that supplies water to transpiring leaves. Strigolactone (SL) signalling restricts cambium-derived xylem vessel formation and influences whole-plant water use, but the tissue in which SL signalling acts to control transpiration, and how this translates into altered stomatal behaviour, has remained unresolved. Here, using cell-type-specific restoration of the SL receptor D14 and stabilisation of the SL signalling mediator SMXL7 in either the xylem-related vasculature or the guard cells of *Arabidopsis thaliana*, we show that SL signalling in the vasculature and not in guard cells is sufficient to determine both xylem vessel formation and daytime stomatal conductance. Vascular manipulation of SL signalling alters leaf hydraulic conductance (K_leaf_) thereby modulating the steady-state stomatal aperture. Moreover, genotypes with enhanced vessel formation and elevated K_leaf_ deplete the reservoir of soil water more rapidly under water deficit. Our results identify vascular development as a decisive site of SL-mediated water-use control and provide experimental evidence that vascular transport capacity is a major determinant of stomatal aperture.

## Introduction

Efficient regulation of water use is essential for plant growth and survival under fluctuating environmental conditions. Transpiration is the dominant driver of water loss in plants, is mostly controlled by adjustable leaf pores, the stomata, and depends on reliable water transport from roots to leaves along the xylem tissue, and through the outside-xylem pathways before evaporating. Functional and anatomical features of both stomata and the vascular system constrain the potential rate of water loss (Venturas et al., 2017; Agustí and Blázquez, 2020). Although rapid adjustments in stomata opening allow plants to respond to short-term environmental changes, whole-plant water balance depends on the available water in soil but is also inherently constrained by the capacity of the vascular system to supply water to the transpiring leaf surface (Ali et al., 2025; Liu et al., 2026). Thus, stomatal aperture is not only a direct output of guard cell regulation, but is also expected to depend on the capacity of the hydraulic system (Hubbard et al., 2001; Meinzer, 2002; Brodribb et al., 2005; Scoffoni et al., 2018).

Xylem vessel number and size are key determinants of xylem water transport along the vasculature and thus influence long-distance water transport and transpirational capacity. Under water limitation, the diameter of newly forming vessels decreases, reducing water transport capacity, and in woody species this is often accompanied by increased vessel frequency (Arend and Fromm, 2007; Bogeat Triboulot et al., 2007; Fichot et al., 2009; Yu et al., 2021; Kong et al., 2023; Gómez-Soto et al., 2025; Zhao et al., 2025). Such anatomical changes can be beneficial to reduce embolism vulnerability, hydraulic efficiency, and recovery following water deficit (Hargrave et al., 1994; Cai and Tyree, 2010; Islam et al., 2018; Jacobsen et al., 2019; Isasa et al., 2023; Jacobsen and Pratt, 2023). While several hormonal pathways influence vascular development (Hunziker and Greb, 2024), recent work has demonstrated that SL signalling can actively modulate cambium-derived vessel element formation in response to water limitation (Zhao et al., 2025). These findings raise the possibility that hormonal regulation of vascular anatomy influences stomatal behaviour indirectly by changing the hydraulic supply available to leaves.

Strigolactones (SLs) are carotenoid-derived phytohormones that regulate multiple aspects of plant development and environmental adaptation (Xie et al., 2016; Yoneyama et al., 2018). SLs are synthesised from β-carotene through the sequential action of DWARF27 (D27), CAROTENOID CLEAVAGE DIOXYGENASE7 (CCD7), CCD8, and MORE AXILLARY GROWTH1 (MAX1) (Booker et al., 2004; Auldridge et al., 2006; Alder et al., 2012; Waters et al., 2012a) and are perceived by the α/β-hydrolase DWARF14 (D14) (Chevalier et al., 2014; Shabek et al., 2018; Seto et al., 2019). Ligand-bound D14 interacts with the F-box protein MAX2 to promote ubiquitination and proteasomal degradation mostly of the SUPPRESSOR OF MAX2 1-LIKE (SMXL) proteins SMXL6, SMXL7, and SMXL8 (Jiang et al., 2013; Zhou et al., 2013; Tal et al., 2022), which function as nuclear transcriptional regulators, thereby controlling transcriptional responses downstream of SL signalling (Soundappan et al., 2015; Wang et al., 2020).

Beyond their roles in shoot branching and vascular development, SLs have been implicated in plant responses to abiotic stress, particularly water deficiency (Bu et al., 2014; Ha et al., 2014; Li et al., 2020b; Yang et al., 2020). In *Arabidopsis thaliana*, mutants impaired in SL biosynthesis or perception, including *d14* and *max2*, display increased shoot water loss and reduced drought tolerance, associated with higher soil water depletion, enhanced wilting, reduced survival under water deficit, and compromised recovery upon rewatering (Bu et al., 2014; Ha et al., 2014). These whole-plant phenotypes are associated with elevated stomatal conductance and reduced stomatal closure, including reduced responsiveness to abscisic acid (ABA) in *max2* mutants, indicating an impaired capacity to downregulate transpirational water loss under stress (Bu et al., 2014). In addition to drought-related responses, loss of SL perception in *d14* and *max2* affects stomatal behaviour in response to other environmental cues, including darkness and elevated CO₂ (Kalliola et al., 2020). In contrast, genetic conditions that promote elevated levels of the proteolytic SL signalling targets SMXL6, SMXL7, and SMXL8, such as in *smxl6;smxl7;smxl8* triple mutants, reduce shoot water loss, lower stomatal conductance, delay wilting, and improve drought resistance and water-use efficiency (Li et al., 2020b; Yang et al., 2020). Together, these observations underline an important role of SL signalling in the control of plant water use. However, none of the studies provided direct evidence whether altered stomatal conductance is caused primarily by direct SL functions in guard cells or by changes in vascular water supply.

Recent work has begun to dissect the water-use phenotypes of SL-related mutants in that regard. Zhao et al. (2025) demonstrated that SL signalling negatively regulates cambium-derived vessel element formation: *d14* and *max2* mutants develop increased numbers of enlarged vessel elements, which enhances xylem transport capacity and long-distance water transport along the vasculature. This increase was consistently accompanied by elevated stomatal conductance under both well-watered and water-deficient conditions. These alterations were observed despite the absence of substantial changes in stomatal density, but in the presence of enlarged stomatal aperture. That study further showed, using expression of *D14* under the cambium- and early-xylem-specific *WOX4* promoter, that restoring SL perception within the vascular domain is sufficient to normalise both vessel formation and transpiration in *d14* mutants, indicating a vascular contribution to the water-use phenotype.

However, two central questions remain. First, although vascular-domain *D14* expression was sufficient to rescue the phenotype, guard cells were never directly manipulated. Because SL signalling is also active in guard cells and has been independently linked to stomatal closure and ABA responses (Lv et al., 2018; Zhang et al., 2018; Kalliola et al., 2020; Song et al., 2022; Visentin et al., 2025), it remained possible that guard cell-autonomous SL signalling contributes to, or is required for, the elevated conductance of SL signalling mutants. Second, it was not established whether the elevated conductance reflects impaired induction of stomatal closure or an altered steady-state aperture, nor whether it is underpinned by a measurable change in leaf hydraulic capacity. Distinguishing a vascular, non-cell-autonomous mechanism from a guard cell-autonomous one would be critical, because stomatal conductance is frequently interpreted as a guard cell-autonomous trait, whereas increased xylem transport capacity could promote wider stomatal apertures by increasing the leaf water potential.

To resolve these questions, we here manipulated SL signalling independently in the vasculature and in guard cells using cell-type-specific promoters. We combined early xylem-specific and guard cell-specific restoration of *D14* in the *d14* mutant with tissue-specific expression of a non-degradable SMXL7 (SMXL7^d53^) protein in a wild-type background causing tissue specific SL signalling disruption. We coupled these targeted perturbations with quantitative vessel anatomy, leaf hydraulic conductance measurements, light-to-dark stomatal kinetics, direct aperture measurements and a soil water-deficit assay. Following this strategy, we show that SL signalling in the vasculature, and not in guard cells, is sufficient to control vessel formation, leaf hydraulic capacity and steady-state stomatal aperture. Our findings identify vascular development as the decisive, non-cell-autonomous determinant of SL-mediated water-use control and, thus, experimentally validate comparative and theoretical studies placing water transport capacity as a primary determinant of stomatal aperture control.

## Results

### Core strigolactone signalling components are broadly expressed across leaf cell types

To address whether SL signalling controls plant water use through regulating stomatal aperture or vascular tissue formation, we first asked where SL signalling components, in addition of being expressed in vascular tissues (Agusti et al., 2011; Chevalier et al., 2014; Bennett et al., 2016; Zhao et al., 2025), are expressed in the leaf. Using published single-cell transcriptomic data (Lee et al., 2025), visualised through the Arabidopsis Developmental Atlas Viewer (http://neomorph.salk.edu:9000/), we found that core SL signalling genes, including *MAX2*, *D14* and *SMXL* family members, were broadly detectable across all leaf cell clusters, including mesophyll, guard cells and vasculature. Expression was generally at low levels and without guard cell enrichment relative to established guard cell markers such as *FAMA* or *SCAP1* (Lee et al., 2025) (Supplementary Fig. S1–S2). Because SL signalling components are expressed broadly and, thus, the tissue in which it acts to control transpiration cannot be inferred from expression alone, we dissected the contributions of vascular and guard cell SL signalling using cell-type-specific promoters to express complementation constructs or dominant-negative disruptors of SL signalling.

### Vascular-specific restoration of strigolactone signalling rescues vessel formation and stomatal conductance

To this end, SL perception was selectively restored in the *d14* mutant using tissue-specific expression of a fluorescently labelled D14 protein (D14-mVenus). Confocal microscopy confirmed that expression driven by the cambium- and early xylem-specific *PHLOEM INTERCALATED WITH XYLEM* (*PXY*) promoter (Shi et al., 2019) was restricted to the cambial and developing xylem region (Fig. 1 A-B), whereas expression under the guard cell–specific *GUARD CELL1* (*GC1*) promoter (Yang et al., 2008) was limited to guard cells, indicating spatially defined restoration of SL signalling (Fig. 1 C-D, Supplementary Fig. S3). Quantitative analysis of hypocotyl cross-sections revealed that vascular-specific expression of *D14* restored vessel element ratio (vessel area relative to total xylem area) in *d14* mutants carrying a *pPXY:D14-mVenus* transgene to wild-type levels (Fig. 1 E-I). In contrast, guard cell–specific *D14* expression in *d14* mutants through the *pGC1:D14-mVenus* transgene did not rescue the increased vessel ratio of *d14* (Fig. 1 E-I). To assess whether changes in vessel anatomy are accompanied by alterations in the xylem differentiation program, *VASCULAR RELATED NAC-DOMAIN PROTEIN 7* (*VND7*) transcript levels were analysed as a molecular marker of developing xylem vessel elements (Kubo et al., 2005; Yamaguchi et al., 2010). In line with the enhanced vessel formation observed in *d14* mutants, *VND7* transcript abundance was elevated relative to wild type and in lines in which *D14* expression was restored specifically in the vasculature *(pPXY:D14-mVenus/d14*). In contrast, guard cell–specific expression (*pGC1:D14-mVenus/d14*), which did not rescue the vessel phenotype, maintained elevated *VND7* levels comparable to *d14 mutants* (Supplementary Fig. S4). Together, these data demonstrated that SL signalling in vascular tissues was sufficient to control vessel formation.

**Figure 1.**
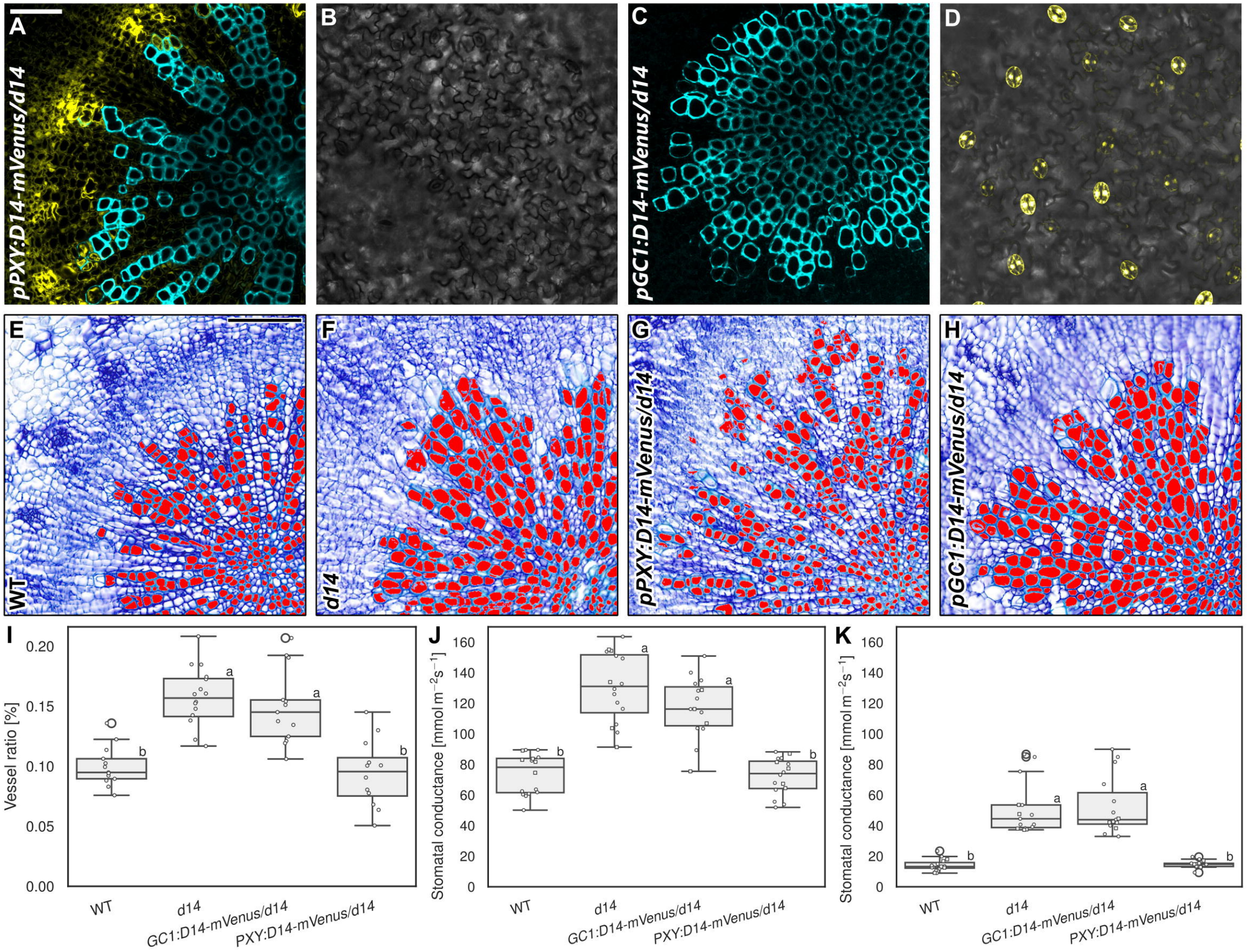
Vascular-specific restoration of SL signalling restores wild type like vessel formation and stomatal conductance (A–D) Confocal images showing tissue-specific expression of D14-mVenus in the *d14* background. mVenus fluorescence is shown in yellow and xylem cell walls are counterstained with Basic Fuchsin and shown in cyan. (A) Hypocotyl cross section of *d14* mutants carrying *pPXY:D14-mVenus* transgene showing vascular-specific expression in the cambial region and in developing xylem vessels. (B) Leaf epidermis of *d14* mutants carrying *pPXY:D14-mVenus* transgene showing absence of signal in guard cells. (C) Hypocotyl cross section of *d14* mutants carrying *pGC1:D14-mVenus* transgene showing absence of vascular expression. (D) Leaf epidermis of *pGC1:D14-mVenus/d14* showing guard cell–specific expression. Scale bar represents 50 µm. **(E–H)** Representative hypocotyl cross-sections stained with toluidine blue of WT (E), *d14* (F) and *d14* mutants carrying *pPXY:D14-mVenus* (G) or *pGC1:D14-mVenus* (H) transgenes. Vessel elements are highlighted in red. **(I)** Quantification of vessel ratio (vessel area relative to total xylem area) n = 12-14. Scale bar represents 50 µm **(J, K)** Stomatal conductance (n = 10) under light conditions (J) and in darkness (K). Conductance was measured on three leaves per plant in two independent experiments. Data represent individual biological replicates (dots) with boxplots indicating median and interquartile range. Different letters indicate significant differences (one-way ANOVA followed by Tukey’s HSD, *p* < 0.05).

Consistent with the anatomical rescue observed in the hypocotyl, stomatal conductance measurements showed that during daytime *d14* mutants carrying a vascular-specific *pPXY:D14-mVenus* transgene exhibited wild type-like stomatal conductance, whereas guard cell specific D14-mVenus expression in the *d14* background (*pGC1:D14-mVenus*/*d14*) did not reduce the elevated daytime conductance observed in *d14* mutants (Fig. 1 J). In darkness, *d14* mutants carrying a *pPXY:D14-mVenus* transgene likewise displayed wild type-like conductance (Fig. 1K), indicating full physiological rescue under conditions promoting stomatal closure. In contrast, *d14* mutants carrying a *pGC1:D14-mVenus* transgene maintained elevated conductance, indicating incomplete stomatal closure similar to *d14* (Fig. 1 J, K).

### Vascular-specific stabilisation of SMXL7 enhances vessel formation and transpiration

To test whether local suppression of SL signalling output in the vasculature is sufficient to phenocopy the vessel and transpiration phenotypes of *d14* mutants, we expressed a fluorescent and non-degradable form of the SL signalling mediator SMXL7 (SMXL7^d53^-mVenus (Liang et al., 2016; Zhao et al., 2025)) either in vascular tissues (*pPXY*) or in guard cells (*pGC1*) in a wild type background. As observed for the D14 protein, confocal microscopy confirmed that SMXL7^d53^-mVenus accumulation driven by the *PXY* promoter was confined to the cambial region, whereas *GC1*-driven expression was confined to guard cells, indicating tissue-specific stabilisation of SL signalling output (Fig. 2 A-D, Supplementary Fig. S3). As expected, vascular-specific expression of SMXL7^d53^-mVenus resulted in a significant increase in vessel element ratio, comparable to the increased vessel ratio observed in *d14* mutants (Fig. 2 E-G, I). In contrast, guard cell–specific SMXL7^d53^-mVenus expression did neither alter vessel number nor xylem organization relative to wild type (Fig. 2 E-F, H-I). Consistently, vascular-specific expression of SMXL7^d53^-mVenus through the *pPXY:SMXL7^d53^-mVenus* transgene in a wild-type background increased *VND7* transcript levels, while guard cell–specific expression (*pGC1:SMXL7^d53^-mVenus*) had no effect relative to wild type (Supplementary Fig. S4). Together, these results demonstrated that inhibition of SL signalling output specifically in vascular tissues is sufficient to enhance vessel formation.

**Figure 2.**
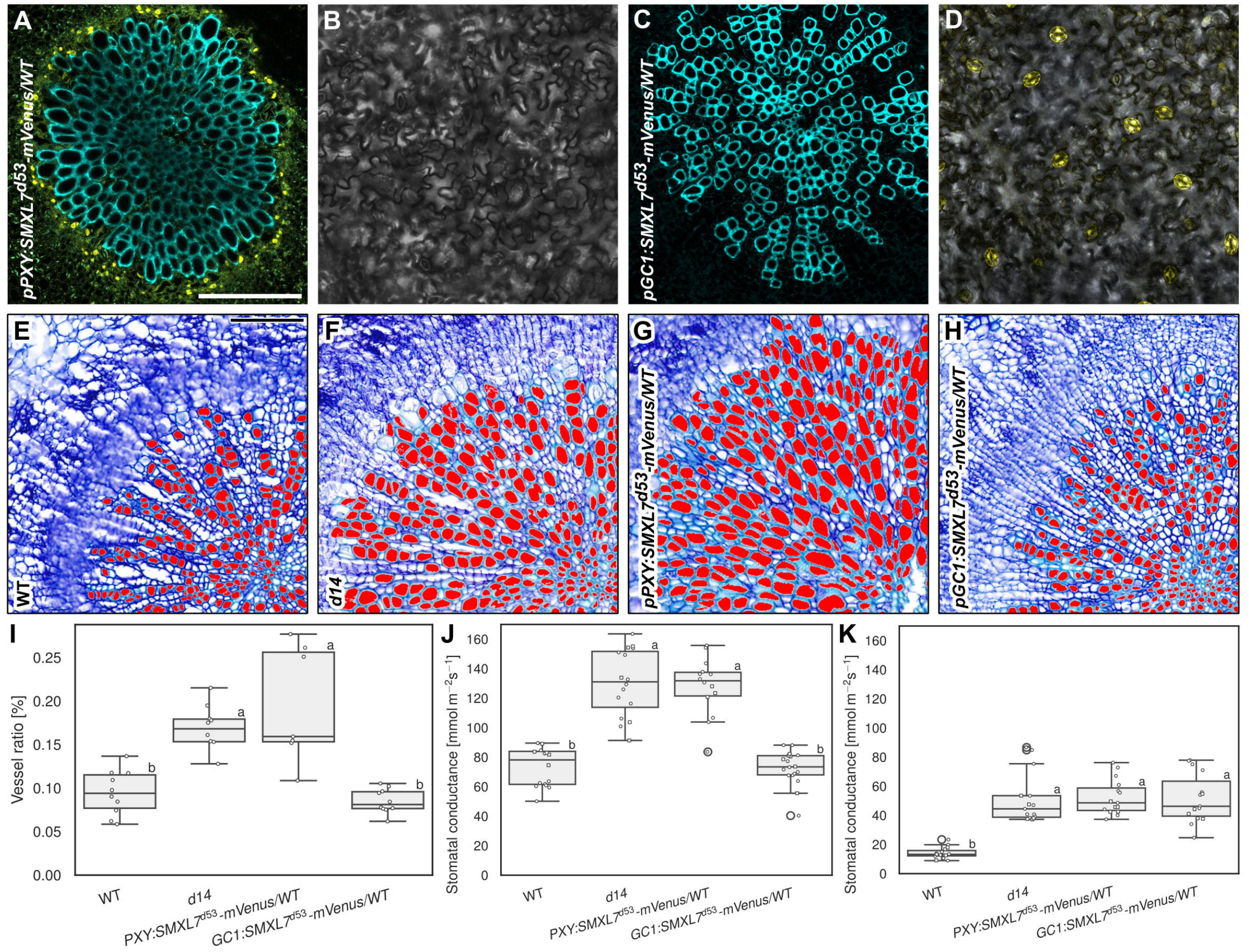
Vascular-specific stabilisation of SMXL7 enhances vessel formation and stomatal conductance (A–D) Confocal images showing tissue-specific expression of SMXL7^d53^-mVenus in a wild-type background. mVenus fluorescence is shown in yellow and xylem cell walls are counterstained with Basic Fuchsin and shown in cyan. (A) Hypocotyl cross section of wild-type plants carrying *pPXY:SMXL7^d53^-mVenus* transgene showing vascular-specific expression in the cambial region and in developing xylem vessels. (B) Leaf epidermis of wild-type plants carrying *pPXY:SMXL7^d53^-mVenus* transgene showing absence of signal in guard cells. (C) Hypocotyl cross section of wild-type plants carrying *pGC1:SMXL7^d53^-mVenus* transgene showing absence of vascular expression. (D) Leaf epidermis of wild-type plants carrying *pGC1:SMXL7^d53^-mVenus* transgene showing guard cell–specific expression. Scale bar represents 50 µm. **(E–H)** Representative hypocotyl cross-sections stained with toluidine blue of WT (E), *d14* (F), and wild-type plants carrying *pPXY:SMXL7^d53^-mVenus* (G) or *pGC1:SMXL7^d53^-mVenus* (H) transgene. Vessel elements are highlighted in red. **(I)** Quantification of vessel ratio (vessel area relative to total xylem area) (n = 7-11). Scale bar represents 50 µm **(J, K)** Stomatal conductance (n = 10) under light conditions (J) and in darkness (K). Conductance was measured on three leaves per plant in two independent experiments. Data represent individual biological replicates (dots) with boxplots indicating median and interquartile range. Different letters indicate significant differences (one-way ANOVA followed by Tukey’s HSD, *p* < 0.05).

Consistent with increased vessel abundance, vascular-specific SMXL7^d53^-mVenus expression caused an increase in stomatal conductance under light conditions, whereas guard cell–specific SMXL7^d53^-mVenus expression did not affect daytime transpiration relative to wild type (Fig. 2 J). In darkness, however, wild type plants carrying either *pPXY:SMXL7^d53^-mVenus* or *pGC1:SMXL7^d53^-mVenus* transgenes exhibited elevated stomatal conductance compared to wild type plants, indicating increased residual stomatal aperture under conditions promoting closure (Fig. 2 K). The interpretation of this effect in darkness is addressed below and in the discussion section.

To independently validate the stomatal conductance phenotypes observed with the LI-600 porometer (LI-COR Biosciences; Fig. 1J–K, Fig. 2J–K), daytime conductance was additionally quantified using an SC-1 leaf porometer (METER Group). Whereas the LI-600 is an open flow-through system that derives conductance from the change in humidity of air passed over the leaf within a few seconds, the SC-1 is a steady-state porometer that calculates conductance from the humidity gradient along a fixed diffusion path between the leaf surface and the sensor, so the two instruments rely on independent measurement principles. The SC-1 measurements reproduced the previously observed trends: genotypes with enhanced vessel formation, including *d14* and wild type plants carrying the *pPXY:SMXL7^d53^-mVenus* transgene, exhibited significantly elevated stomatal conductance compared with wild type, whereas vascular-specific restoration of SL perception in *d14* mutants by the *pPXY:D14-mVenus* transgene reduced conductance to wild type-like levels (Supplementary Fig. S5). Guard cell–specific restoration of *D14* expression in the *d14* background (*pGC1:D14-mVenus*) did not reduce the elevated daytime stomatal conductance, consistent with its failure to rescue vessel anatomy (Supplementary Fig. S5). Likewise, vascular-specific expression of SMXL7^d53^-mVenus in wild type plants increased conductance, whereas guard cell–specific SMXL7^d53^-mVenus expression in a wild-type background did not alter daytime conductance relative to wild type (Supplementary Fig. S5). Thus, two independent measurements consistently demonstrated that enhanced stomatal conductance correlated with SL signalling in the vasculature and associated enhancement of vessel formation.

To exclude altered root growth as a contributing factor to differences in water use and drought response, primary root length was quantified across all genotypes. Primary root length of *d14* mutants, of *d14* mutants carrying either *pPXY:D14-mVenus* or *pGC1:D14-mVenus* transgenes and of wild-type plants carrying a *pGC1:SMXL7^d53^-mVenus* transgene did not differ significantly from wild type. Only wild-type plants carrying a *pPXY:SMXL7^d53^-mVenus* transgene developed significantly shorter primary roots (Supplementary Fig. S6). Because *d14* mutants displayed elevated transpiration with wild type-like root length, and *pPXY:SMXL7^d53^-mVenus* plants depleted soil water faster despite shorter roots, altered transpiration and drought sensitivity are unlikely to arise from enhanced root elongation or soil exploration capacity.

### Elevated stomatal conductance reflects increased steady-state aperture rather than impaired stomatal closure

To determine whether elevated stomatal conductance in darkness (Fig. 1 K, Fig. 2 K) reflects impaired regulation of stomatal closure or an altered steady-state aperture, stomatal kinetics were analysed using the Li-COR 6800 portable photosynthesis system during the transition from light conditions to darkness (Fig. 3A–C). As before, under light conditions, *d14* mutants, *d14* mutants carrying *pGC1:D14-mVenus*, and wild-type plants carrying *pPXY:SMXL7^d53^-mVenus* transgenes exhibited elevated stomatal conductance relative to wild type, consistent with their enhanced vessel formation (Fig. 3A, C). In contrast, vascular-specific restoration of SL signalling in *d14* (*pPXY:D14-mVenus*) or guard cell–specific expression of *SMXL7^d53^-mVenus* (*pGC1:SMXL7^d53^-mVenus*) in wild type backgrounds restored daytime stomatal conductance to wild type-like levels (Fig. 3A, C).

**Figure 3.**
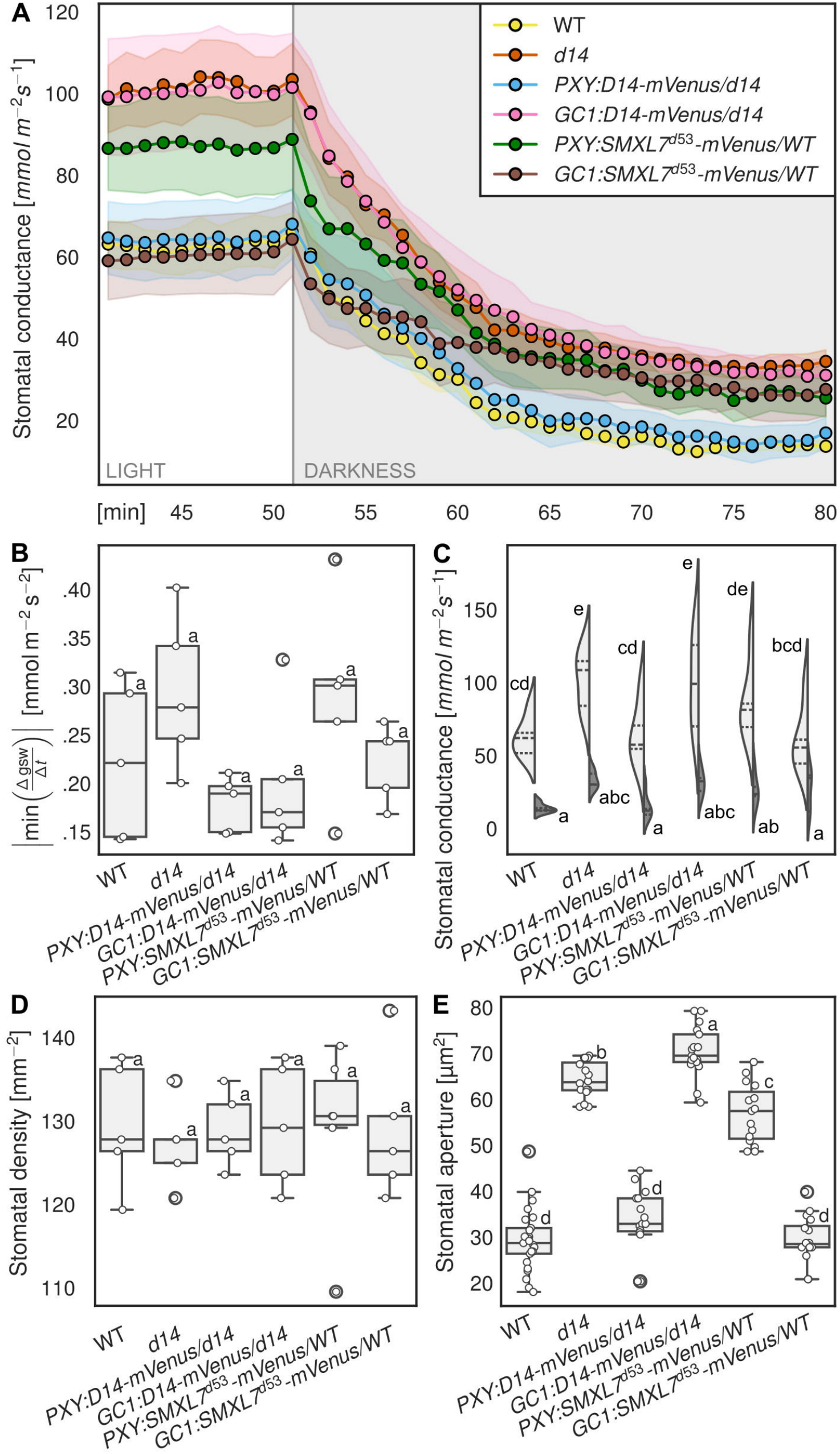
Elevated stomatal conductance reflects increased steady-state aperture rather than altered closure kinetics (A–C) Stomatal conductance dynamics measured using the LI-6800 portable photosynthesis system (n = 5). (A) Stomatal closure kinetics of the indicated genotypes. The graph shows the last 10 min of steady-state stomatal conductance under light conditions (min 40–50), followed by stomatal conductance measurements in darkness for 25 min (min 51–70). The transition from light to darkness is indicated by a vertical dashed line. Shaded areas represent ± SD. (B) Stomatal closure speed quantified as the maximum slope (Slmax) following the transition from light to darkness. Slmax was determined 5 min after the transition using a sigmoidal fit to the conductance curve. (C) Stomatal conductance under steady-state conditions. Values represent the mean stomatal conductance during the last 5 min in light (white) and residual stomatal conductance in darkness (gray). **(D)** Stomatal density (stomata mm⁻²) of the indicated genotypes. Density was determined from abaxial leaf epidermal imprints using the same leaves as used for LI-6800 measurements (n = 5). **(E)** Stomatal aperture quantified as stomatal pore area (µm²). Aperture measurements were performed on the same leaves used for stomatal density and gas-exchange measurements (n = 5 plants; dots represent individual stomata). Unless stated otherwise, data represent individual biological replicates (dots) with boxplots indicating median and interquartile range. Different letters indicate significant differences between genotypes (one-way ANOVA followed by Tukey’s HSD test, *p* < 0.05).

To directly assess whether altered SL signalling affects stomatal closure kinetics, the light-to-dark transition was used as a defined stimulus to induce stomatal closure. As a result, stomatal closure speed was comparable across all genotypes (Fig. 3B), indicating that the induction and kinetics of stomatal closure are not impaired by SL signalling in either vascular tissues or guard cells. However, the residual stomatal conductance reached in darkness tended to remain higher in *d14*, *d14* plants carrying *pGC1:D14-mVenus*, and wild-type plants carrying either *pPXY:SMXL7^d53^-mVenus* or *pGC1:SMXL7^d53^-mVenus* transgenes, whereas *pPXY:D14-mVenus* plants reached wild type-like levels (Fig. 3A, C). Although these differences did not reach statistical significance in the LI-6800 measurements (Fig. 3C), they were consistent with the significantly elevated dark conductance of these genotypes measured with the LI-600 porometer (Fig. 1 K, Fig. 2 K). Notably, guard cell–specific stabilisation of SMXL7 (*pGC1:SMXL7^d53^-mVenus*/WT) resulted in elevated stomatal conductance specifically in darkness despite wild type-like daytime conductance (Fig. 2 J, K), indicating that SMXL7 influences the extent, but not the rate, of dark-induced stomatal closure.

To link stomatal anatomy with steady-state gas exchange and stomatal kinetics, anatomical analyses were performed on the same leaves used for Li-COR 6800 gas-exchange analyses. Stomatal density remained unchanged across genotypes (Fig. 3 D, Supplementary Fig. S7). Direct measurements of stomatal aperture confirmed that elevated residual conductance was associated with increased steady-state stomatal opening (Fig. 3 E, Supplementary Fig. S8). Thus, elevated conductance reflected altered steady-state stomatal aperture rather than differences in stomatal patterning. Together, these results demonstrated that SL signalling does not affect the kinetics of stomatal closure but instead modulates the steady-state aperture. Strikingly, this seems to be primarily driven by the putatively higher water transport capacity due to an increased number of vessels rather than a stomata-specific process. The only alteration of stomata behaviour not associated with altered vessel formation was the elevated darkness conductance of guard cells in the *pGC1:SMXL7^d53-^mVenus* line. Taking into account the broad, non-guard cell-enriched expression of SL components (Supplementary Fig. S1-S2), we interpret this isolated effect in the discussion section.

### Strigolactone signalling restricts leaf hydraulic conductance

To test whether anatomical changes within the xylem indeed altered hydraulic conductance capacity, leaf hydraulic conductance (K_leaf_) was determined by measuring the transpiration rate (E) and the difference in water potential between non-transpiring and transpiring (Δψ_leaf_). Because non-transpiring (covered) leaves equilibrate with the stem xylem, ΔΨl_eaf_ represents the water potential drop across the transpiring leaf, and K_leaf_ was calculated as K_leaf_ = E / ΔΨ_leaf_, i.e. the area-normalised transpirational water flux (mmol m⁻² s⁻¹) per unit water potential driving force (MPa), expressed in mmol m⁻² s⁻¹ MPa⁻¹ (Supplementary Fig. S9). *d14* mutants and wild-type plants carrying *pPXY:SMXL7^d53^-mVenus* transgenes exhibited significantly higher K_leaf_ than wild type, meaning increased leaf hydraulic capacity under compromised SL signalling in the vasculature (Fig. 4 A). Both genotypes with increased K_leaf_ displayed increased daytime stomatal conductance (Fig. 1-3), indicating a tight linkage of leaf hydraulic capacity and transpiration. Notably, K_leaf_ was highest in *d14*, intermediate in *pPXY:SMXL7^d53^-mVenus* plants, and lowest in wild-type.

**Figure 4.**
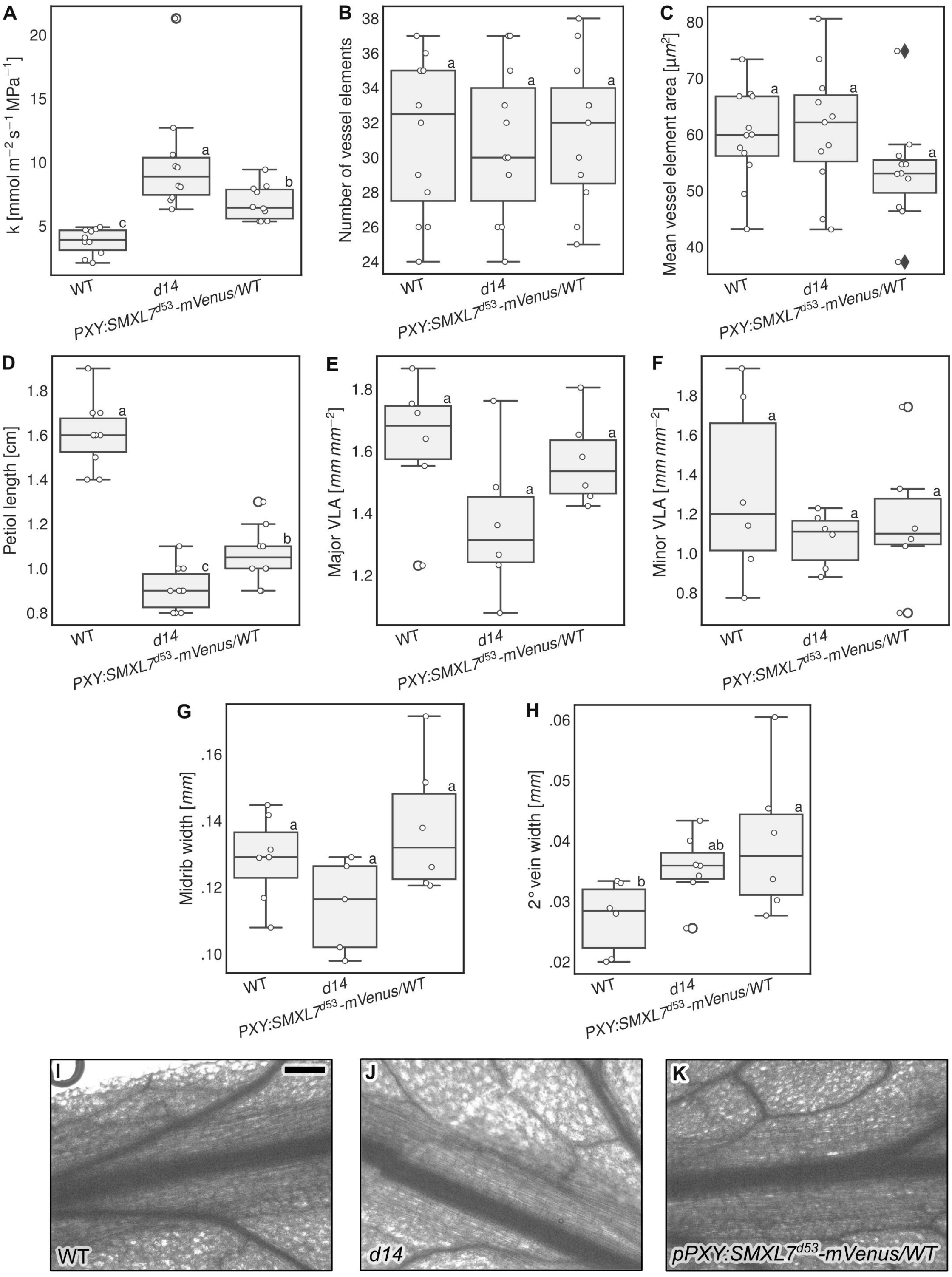
Reduced SL signalling increases leaf hydraulic conductance without major changes in petiole vessel anatomy or vein density. **(A)** Leaf hydraulic conductance (K_leaf_) of the indicated genotypes (n = 10) measured using the evaporative flux method. K_leaf_ was calculated from transpiration rate (E) and the difference in leaf water potential (ΔΨ_leaf_) between transpiring and non-transpiring leaves. K_leaf_, transpiration rate (E), and ΔΨ_leaf_ values used for calculation are shown in Supplementary Fig. S9. **(B)** Number of vessel elements per petiole cross section (n = 10-11). **(C)** Mean petiole vessel element area (µm²). (n = 10-11) **(D)** Petiole length (cm) (n = 10). **(E)** Major vein length per area (major VLA; mm mm⁻²) (n = 5-6). **(F)** Minor vein length per area (minor VLA; mm mm⁻²) (n=5-6). **(G)** Midrib width (mm) (n = 5-6). **(H)** Second-order vein width (mm) (n = 6-7). **(I-K)** Representative images of second-order veins from cleared leaves of the indicated genotypes stained with safranin and fast green. Scale bar: 250 µm. Data represent individual biological replicates (dots) with boxplots indicating the median and interquartile range. Whiskers extend to the minimum and maximum values. Different letters indicate statistically significant differences between genotypes (one-way ANOVA followed by Tukey’s HSD test, *p* < 0.05).

To assess whether increased K_leaf_ is associated with altered petiole vessel anatomy, petiole cross-sections were analysed in wild type, *d14*, and wild type plants carrying *pPXY:SMXL7^d53^-mVenus* transgenes (Supplementary Fig. S10). Quantification revealed no significant differences in petiole vessel number or mean vessel element area among the three genotypes (Fig. 4 B,C). However, petiole length differed significantly among genotypes, being longest in wild type, shortest in *d14*, and intermediate in *pPXY:SMXL7^d53^-mVenus* plants (Fig. 4D). This pattern was inversely related to the observed K_leaf_: Genotypes with shorter petioles showed higher K_leaf_. Since a shorter petiole shortens the path length for axial water transport, and thus lowers hydraulic resistance, this may contribute to the observed K_leaf_ differences. To further assess whether leaf vascular architecture contributes to altered K_leaf_, vein length per area (VLA) and vein width were quantified (Fig. 4 E-H, Supplementary Fig. S11). Major VLA and minor VLA did not differ significantly among wild type, *d14*, and *pPXY:SMXL7^d53^-mVenus* plants (Fig. 4 E-F), indicating that overall vein density was not altered by reduced SL signalling. Midrib width likewise did not differ significantly among genotypes (Fig. 4 G), which was in contrast to second-order vein width (Fig. 4 H-K, Supplementary Fig. S12). Wild-type plants exhibited the smallest second-order veins, whereas wild type plants carrying *pPXY:SMXL7^d53^-mVenus* transgenes showed significantly increased second-order vein width. *d14* mutant plants displayed intermediate values that were neither significantly different from wild type nor wild type plants carrying *pPXY:SMXL7^d53^-mVenus* transgenes (Fig. 4 H). Together, these results indicated that increased K_leaf_ is not associated with changes in petiole vessel abundance, mean petiole vessel size, major or minor VLA, or midrib width, but is accompanied by reduced hydraulic path length (shorter petiole) and, specifically in *pPXY:SMXL7^d53^-mVenus* plants, increased second-order vein thickness.

### Vascular-specific stabilisation of SMXL7 increases susceptibility to soil water deficit

To determine whether enhanced vessel formation and elevated stomatal conductance increase susceptibility to soil water deficit, plants were subjected to a water deficiency assay in which pots were fully saturated and watering was withheld for 2.5 weeks. Water loss was quantified by measuring pot weight at the end of the stress treatment. Wild-type plants carrying the *pPXY:SMXL7^d53^-mVenus* transgene, which exhibited enhanced vessel formation, elevated stomatal conductance and increased K_leaf_ showed a pronounced reduction in pot weight compared to wild type plants, indicating accelerated water depletion (Fig. 5). In contrast, wild type plants carrying the *pGC1:SMXL7^d53^-mVenus* transgene, which only showed increased stomatal conductance in darkness, did not significantly alter pot weight relative to wild type (Fig. 5). Consistent with previous reports (Li et al., 2020a; Zhang et al., 2024), *d14* mutants likewise displayed enhanced water loss under soil drying conditions. These findings demonstrated that elevated stomatal conductance associated with vascular-specific suppression of SL signalling leads to increased transpirational water loss during soil drying, potentially enhancing susceptibility to water limitation.

**Figure 5.**
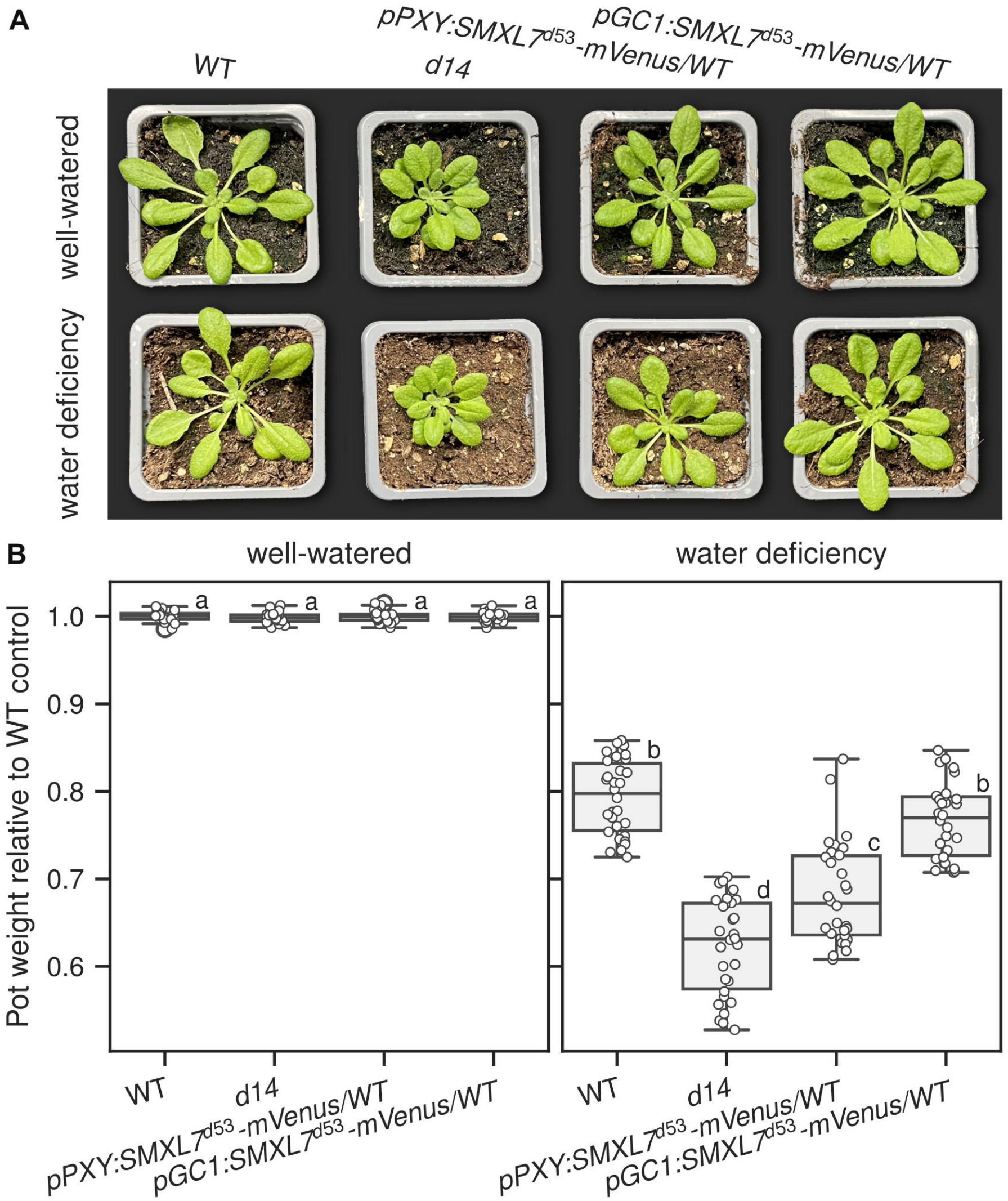
Vascular-specific suppression of SL signalling enhances susceptibility to soil water deficit. **(A)** Representative images of the indicated genotypes grown under well-watered conditions (top row) or subjected to water deficiency (bottom row). **(C)** Pot weight after treatment, expressed relative to the well-watered wild-type (WT) control. Values represent the average pot weight per plant for the indicated genotypes under well-watered (n = 20) and water-deficient conditions (n = 20). Lower values indicate greater water loss during the soil drying period. Data represent individual biological replicates (dots) with boxplots indicating the median and interquartile range. Whiskers extend to the minimum and maximum values. Different letters indicate statistically significant differences between genotype × treatment combinations (one-way ANOVA followed by Tukey’s HSD test, *p* < 0.05).

## Discussion

### Strigolactone signalling in the vasculature is sufficient to control transpiration

SLs have been described as positive regulators of responses to limited water availability, and the enhanced drought susceptibility of SL signalling mutants has largely been attributed to delayed ABA-induced stomatal closure or a thinner cuticle (Bu et al., 2014; Ha et al., 2014; Li et al., 2020a). However, because SL signalling also restricts vessel development and water transport along the vasculature (Zhao et al., 2025), altered stomatal conductance in these mutants may not originate from guard cell-autonomous defects but from increased hydraulic supply capacity. The key unresolved question was therefore whether SL signalling controls stomatal aperture directly in guard cells or indirectly through effects on vascular development.

Using a tissue-specific genetic approach, we demonstrated that SL signalling in the vasculature was sufficient to determine wild type-like vessel formation and stomatal conductance. Vascular-specific restoration of *D14* gene activity in the *d14* mutant through a *pPXY:D14-mVenus* transgene fully rescued xylem vessel ratio to wild-type levels and restored stomatal conductance. In contrast, guard cell-specific *D14* expression in *D14*-deficient backgrounds failed to rescue wild type like vessel development or transpiration. These findings show that SL signalling in guard cells does not indirectly influences vessel formation and that the enhanced transpiration found in *d14* arises from impaired SL signalling within vascular tissues.

In turn, vascular stabilisation of a non-degradable SMXL7 (SMXL7^d53^) in wild-type plants enhanced vessel formation and increased conductance to levels comparable to *d14*, while guard cell-specific SMXL7 stabilisation did not. Together, these complementary gain- and loss-of-function experiments demonstrated that modulation of SL signalling specifically in the vasculature was sufficient to enhance vessel formation and transpiration. In darkness, *d14*, *pGC1:D14-mVenus* and both SMXL7^d53^ lines maintained elevated conductance, whereas *pPXY:D14-mVenus* was rescued to wild-type levels, indicating that guard cell-autonomous SL signalling may contribute to the steady-state aperture reached in darkness. Yet, we found the primary and dominant effect on transpiration results from the increased hydraulic conductivity likely due to additional and larger vessel elements formed in the absence of vascular SL signalling.

### Vascular SL signalling affects steady-state stomatal aperture rather than closure kinetics

A key mechanistic question is whether the higher transpiration of SL signalling mutants, particularly in darkness, reflects defective closure dynamics or an enlarged aperture. In light-to-dark transitions, the maximum slope of the sigmoidal closure fit did not differ between genotypes, indicating that closure kinetics are not impaired by altered SL signalling in either tissue. In addition, direct aperture measurements confirmed that conductance differences were associated with enlarged steady-state aperture rather than altered stomatal density.

Guard cell-specific stabilisation of SMXL7^d53^ elevated conductance only in darkness, without affecting daytime conductance, closure kinetics or vessel anatomy. We refrain from interpreting this as a genuine guard cell-autonomous SL function, for two reasons. First, published single-cell data (Lee et al., 2025) show that *MAX2*, *D14* and *SMXL* family members, including *SMXL7*, are expressed broadly and at low levels across leaf cell types. Strong ectopic *GC1*-driven accumulation of a non-degradable repressor may therefore not reflect an endogenous guard cell role. Second, guard cell closure responses to the synthetic SL analogue GR24 could not be reproduced previously (Kalliola et al., 2020). We therefore treat this darkness effect, at most, as a minor contribution to the dark aperture set-point that we cannot confidently attribute to endogenous guard cell SL signalling. Importantly, this line showed no accelerated water loss under soil drying, so it does not account for the water-use phenotype, which solely arises from the role of SL signalling in vascular development.

### Vascular SL signalling connects vessel differentiation to stomatal aperture through hydraulic capacity

Xylem vessels are the primary conduits for long-distance water transport, and xylem transport capacity (i.e. hydraulic conductivity) increases with vessel number and/or diameter (Zach et al., 2010; Kim et al., 2014). The enhanced vessel formation in *d14* and vascular SMXL7^d53^ lines is therefore expected to increase stem hydraulic conductivity. Consistent with this, *VND7*, a NAC-domain master regulator of vessel differentiation and secondary cell wall formation (Kubo et al., 2005), was upregulated in genotypes with enhanced vessel formation and restored to wild-type levels upon vascular *D14* rescue, providing molecular evidence that SL signalling modulates the xylem developmental programme. Leaf hydraulic conductance was likewise increased in *d14* and *pPXY:SMXL7^d53-^mVenus* plants, linking altered SL signalling to increased water transport capacity at the leaf level.

A higher transport capacity enables higher water supply to the leaf during transpiration, preventing large declines in leaf water potential and allowing a greater steady-state aperture (Sack and Holbrook, 2006). In this framework, stomata remain more open not because closure is impaired but because xylem delivery is enhanced, consistent with vascular *D14* restoration (*pPXY:D14-mVenus*) simultaneously rescuing vessel differentiation and conductance, whereas guard cell restoration (*pGC1:D14-mVenus*) does not.

Notably, the elevated K_leaf_ did not follow the expectation that K_leaf_ scales with vein density within and across species: major and minor VLA, midrib width, and petiole vessel number and area were unchanged between genotypes. Instead, the strongest correlate of K_leaf_ was petiole length, which varied inversely with K_leaf_ (longest in wild type, shortest in *d14*). A shorter petiole shortens the axial path and lowers hydraulic resistance, offering a parsimonious explanation for the graded K_leaf_ differences. Increased second-order vein width, seen only in *pPXY:SMXL7^d53-^mVenus* plants, may also contribute to higher K_leaf_ but cannot be the main determinant, as it was absent in *d14* mutants. However, K_leaf_ can also be determined by anatomical variation in the water transport pathways outside the xylem, as has been shown among different Arabidopsis genotypes (Caringella et al., 2015). Thus, vascular SL signalling may control hydraulic conductivity though its regulation of the plant vasculature. If disturbed, genetically enhanced plant hydraulic capacity seemed to be compensated through diverse anatomical and physiological adaptations like anatomical changes to leaf hydraulics (i.e. petiole length) and stomatal aperture. Our previous study showed that ABA biosynthesis and stomatal density mutants do not display comparable enhanced vessel formation (Zhao et al., 2025), supporting a direct and specific role of SL signalling in vascular development only.

### Enhanced vessel formation increases susceptibility to water limitations

In a soil-based water deficiency treatment, genotypes with enhanced vessel formation and elevated daytime conductance (*d14* and *pPXY:SMXL7^d53^-mVenus*) showed significantly lower pot weight at the end of the drying period, indicating increased whole-plant water consumption. In contrast, guard cell-specific SMXL7 stabilisation, which raised conductance only in darkness, did not accelerate water depletion. These findings directly link vascular anatomy, steady-state conductance, K_leaf_ and whole-plant water use under drought.

A comparable relationship between vessel morphology, hydraulic conductance and drought sensitivity exists in other systems. In common bean, variation in root metaxylem vessel number and diameter influenced axial conductance and transpiration per unit leaf area, with high-conductance genotypes showing greater drought sensitivity. Variation among peach rootstocks was similarly linked to axial conductance and whole-plant performance (Tombesi et al., 2010; Strock et al., 2021). These findings support a general hydraulic trade-off in which enhanced axial conductance promotes higher transpiration under favourable conditions but predisposes plants to faster soil water depletion during drought. Although we cannot exclude the possibility that a non-hydraulic signal generated in the vasculature downstream of SL signalling determines stomata aperture, the adjustments to leaf anatomy suggest that increased axial transport capacity is the primary reason for higher transpiration. We propose that, by restricting vessel formation SL signalling limits axial hydraulic capacity and constrains steady-state conductance, functioning as a developmental mechanism that modulates whole-plant water use and contributes to drought resilience by limiting excessive hydraulic capacity. This interpretation is supported by recent experimental data coming from poplar. *walls are thin* (*wat*) mutants, deficient for a putative tonoplast-localized auxin transporter, form more but smaller vessel elements and are, at the same time, more drought resistant (Gómez Soto et al., 2025). Similarly, the activity of the *ETHYLENE RESPONSE FACTOR 15* (*PtoERF15*) gene, associated with jasmonic acid signalling, is negatively correlated with vessel size and positively correlated with drought resistance (Kong et al., 2023). Thus, genetic evidence for a so far purely comparative and theoretical connection between plant water transport capacities and water usage is currently emerging.

### A hierarchical model of SL-dependent water-use control

Taken together, our findings support a hierarchical model. At the developmental level, vascular SL signalling restricts vessel differentiation and thereby constrains axial transport and, as a consequence, leaf hydraulic capacity, defining the steady-state aperture and baseline transpiration under non-stress conditions; under water deficit, the enhanced capacity of SL signalling mutants accelerates soil water depletion. At the cellular level, guard cell SL signalling may modulate the dark aperture set-point but does not determine daytime conductance. Thus, by genetically separating vascular and guard cell functions, this study identifies the vasculature as a decisive site of action for whole plant water use and steady-state stomatal aperture as the consequential and relevant output.

## Material and Methods

### Plant material

All plant lines used in this study were *Arabidopsis thaliana* (L.) Heynh. plants of the accession Columbia (Col-0). Mutant *d14-1* (WiscDsLoxHs137_07E; (Waters et al., 2012b)) was obtained from David Nelon (UC Riverside, USA). Other transgenic lines were generated through the floral dipping as described previously (Clough and Bent, 1998). The *Agrobacterium tumefaciens* strains C58C1: RifR carrying the *pSoup* plasmid (TetR) or ASE: KanR, CamR with *pSoup+* plasmid (TetR) were used for transformation.

### Plant growth conditions

Seeds were surface sterilized by 70 % ethanol containing 0.02 % Tween-20, stratified at 4°C for 3 days in the dark, and sown on 0.8 % w/v agar in 1/2 Murashige and Skoog (MS) medium supplemented with 1 % w/v sucrose. Seedlings were grown in short-day conditions (SD; 10 h light and 14 h darkness) at 21–22°C. Seedlings for reporter activity analysis were transferred five days after germination to pots filled with a 4:1 mixture of soil and vermiculite and continued growing in SD for five weeks. Procedures for water deficiency treatment are described below. Plants for the LiCOR measurements were performed at Bern University in the group of Prof. Dr. Michael Raissig (SD; 8 h light (22°C) and 16 h darkness (18°C)).

### Vector constructions

All constructs were generated by Green Gate cloning using the Green Gate modules *pGGA000-pGGF000* and the destination vector *pGGZ003* (Lampropoulos et al., 2013). Constructs were generated based on modules listed in Supplementary Table S1. The *GC1* promotor was amplified from genomic DNA with oligos listed in Supplementary Table S2, digested with Eco31I and the purified product was ligated into *pGGA000* (Lampropoulos et al., 2013).

### qRT-PCR

Hypocotyls from four-week-old plants were harvested, immediately frozen in liquid nitrogen, and mechanically disrupted using a bead mill (Retsch GmbH, Haan, Germany). Total RNA was isolated according to the manufacturer’s instructions using the RNeasy Mini Kit (Qiagen). Genomic DNA was removed by DNase treatment, and cDNA synthesis was performed following the instructions of the RevertAid First Strand cDNA Synthesis Kit (Thermo Scientific, Waltham, USA). Transcript levels were quantified by quantitative real-time PCR (qPCR) using a Rotor-Gene Q instrument (Qiagen, Hilden, Germany) and a 2× qPCRBIO SyGreen Lo-ROX master mix (PCR Biosystems; PB20.11).

### Confocal microscopy

Hypocotyls were fixed overnight at room temperature in 4 % (w/v) paraformaldehyde (PFA) dissolved in PBS and subsequently washed twice with PBS. Tissues were embedded in 8 % low-melting-point agarose and sectioned into 100 μm thick cross sections using a VT1000 S vibratome (Leica Microsystems, Mannheim, Germany). Sections were stained overnight with 0.2 % Basic Fuchsin in ClearSee solution (10 % xylitol, 15 % sodium deoxycholate, and 25 % urea). After staining, samples were washed twice with ClearSee and stored in ClearSee solution until analysis. Leaf samples used to assess reporter activity were analysed without fixation or clearing. Confocal microscopy was performed using a Stellaris 8 confocal microscope (Leica Microsystems, Mannheim, Germany) equipped with 2.5× and 20× air objectives and 40× or 63× water-immersion objectives. Fluorescence was excited using either an argon laser or a DPSS diode and detected with PMT or HyD detectors. mVenus fluorescence was excited at 515 nm and detected in the 530–540 nm emission range, while Basic Fuchsin fluorescence was excited at 561 nm and detected between 600 and 650 nm.

### Histological analysis and toluidine blue staining

Histological analysis and vessel quantification were performed as described in (Zhao et al., 2023). The vessel ratio was calculated as the total vessel area divided by the xylem area.

### Soil based water deficiency treatment to measure pot weight decrease in response to water limitation

Seeds were germinated on half-strength MS medium, and seedlings were transferred to soil at five days after germination (DAG). To ensure uniform soil volume, pots were prepared one day prior to transfer with 70 g of soil, and nematode solution was applied evenly to all pots using a watering can. After transfer, all trays were covered with a transparent lid for three days. At 8 DAG, when the lid was removed, all pots were saturated with water by filling the trays and allowing the pots to stand in water for 30 min. Thereafter, pots assigned to the water deficiency treatment were not watered further for the duration of the treatment (2.5 weeks), whereas the well-watered control group was maintained under sufficient watering throughout the experimental period. During the treatment, pots were regularly rotated to ensure an equal reduction in soil water potential across all genotypes. Pot weight was measured 3.5 weeks after germination. Control pots were saturated with water on the day preceding pot weight determination.

### Stomatal conductance measurements SC-1 porometer measurements

For stomatal conductance measurements, the SC-1 Leaf Porometer (METER Environment®, Meter Group, Pullman, USA) was used according to the manufacturer’s instructions. Calibration was performed before each measurement. For each plant, three well-expanded leaves were selected. Measurements were randomized across the day with replicates of each genotype distributed throughout the measurement period.

### Li-COR 600 porometer measurements

Measurements were performed on fully expanded leaves grown for six weeks under short-day conditions. Stomatal conductance was measured by attaching the porometer to the central region of the leaf under each condition. Measurements under light conditions were conducted in the morning, 1 h after the growth chamber lights were switched on (ambient light intensity of 145 μmol PAR m⁻² s⁻¹). Measurements under dark conditions were performed 1 h after the chamber lights were switched off. An Li-COR 600 porometer (LI-COR Biosciences Inc., Lincoln, NE, USA) was used according to the manufacturer’s instructions. Measurements were performed in manual mode under light conditions and in barcode dark mode under darkness. Data were recorded automatically once the stability criteria defined in the instrument configuration were met.

### Li-COR-6800 stomatal kinetic measurements

Gas exchange measurements were performed on fully expanded leaves on plants grown for six weeks under short-day conditions, using a Li-COR 6800 Portable Photosynthesis System (LI-COR Biosciences Inc., Lincoln, NE, USA) equipped with a Multiphase Flash Fluorometer (6800-01A) chamber and analysed by using the LiCOR R package Licornetics ((Berg et al., 2025) https://github.com/lbmountain/licornetics). Measurements were conducted using the 2 cm² leaf chamber, which was completely filled by the leaf area; therefore, no normalization to leaf size was required. For stomatal response experiments, light-to-dark transitions were applied to assess stomatal closure kinetics. Chamber conditions were set to a flow rate of 500 μmol s⁻¹, fan speed of 10,000 rpm, leaf temperature of 22°C, relative humidity of 40 %, CO₂ concentration of 400 μmol mol⁻¹, and photosynthetically active radiation (PAR) of 500 μmol m⁻² s⁻¹ followed by darkness (0 μmol m⁻² s⁻¹). Plants were exposed to light for 50 min (10 min per light step) before transition to darkness. Measurements were continued in darkness for 30 min. Data was recorded automatically at 1 min intervals. Relative stomatal conductance to water vapor (gsw) was calculated by normalizing gsw values to the maximum gsw observed for each leaf, enabling comparison of stomatal response kinetics independent of absolute gsw values and minimizing the influence of stomatal density and leaf area.

### Leaf hydraulic conductance measurements

Leaf hydraulic conductance was measured in the group of Prof. Dr. Michael Raissig. For the measurement plants were grown for five weeks. On the day of measurement, plants were transferred in the morning to long-day conditions (12 h light at 22°C and 12 h darkness at 18°C) and allowed to acclimatize for at least 2 h prior to measurement. Pots were fully watered the night before measurements. Measurements were performed between 09:30 and 16:00, and genotypes were randomized throughout the day to minimize diurnal and experimental bias. Leaf hydraulic conductance was determined using the evaporative flux method from measurements of transpiration rate (E) and the difference in leaf water potential (ΔΨ_leaf_) between transpiring and non-transpiring leaves: ΔΨ_leaf_ = Ψ_leaf_ (non-transpiring) − Ψ_leaf_ (transpiring), and K_leaf_ = E / ΔΨ_leaf_. Transpiration rate was measured using a Li-COR 6800 Portable Photosynthesis System under controlled conditions (flow rate 500 μmol s⁻¹, fan speed 10,000 rpm, block temperature 25°C, relative humidity 40 %, CO₂ concentration 400 μmol mol⁻¹, PAR 1000 μmol m⁻² s⁻¹). Leaves were equilibrated for 20 min before data logging every 30 s. A non-transpiring reference leaf was enclosed in a humidified plastic bag 1.5 h prior to measurement to suppress transpiration and approximate stem water potential. Following gas exchange, both leaves were excised, sealed in humidified plastic bags, equilibrated in darkness for 20 min, and leaf water potential was measured using a Model 600 pressure chamber (PMS Instrument Company). Pressure was applied until xylem sap appeared at the cut petiole surface, and the balancing pressure was recorded as Ψ_leaf_. K_leaf_ was calculated from E and ΔΨ_leaf_ for each individual replicate and averaged per genotype.

### Leaf clearing and vein system quantification

Leaves used for hydraulic measurements were excised along the midrib, and one half was used for vein analysis. Leaves were cleared in 95 % ethanol:acetic acid (7:1, v/v) and stained sequentially with 1 % safranin and 1 % fast green to enhance vein contrast, rinsed in ethanol, and transferred to water overnight. For major veins, samples were scanned at 600 dpi (Ricoh IM C4500). For higher-order veins, images were acquired using a DMIRB microscope with a 5× objective. Vein lengths were traced in Fiji (ImageJ). Vein length per area (VLA) was calculated as vein length divided by leaf area. First- and second-order veins were normalized to total leaf area, while higher-order veins were normalized to image area.

### Leaf vein width measurements

Midrib width and second-order vein width were measured from cleared leaves using Fiji (ImageJ). Measurements were taken at comparable positions across samples, and mean values per leaf were calculated.

### Stomatal imprints

To obtain imprints of the abaxial leaf surface, a small drop of instant adhesive glue (UHU Sekundenkleber blitzschnell; UHU, Bühl, Germany) was applied to a Superfrost™ microscope slide, and the leaf was gently pressed onto the glue for approximately 2 s. After removal of the leaf, the imprints were visualized using a DMIRB microscope (Leica Microsystems) equipped with a 20× objective under bright-field illumination. For each imprint, five images were acquired from the central region of the leaf. Stomatal density was determined by manually counting stomata using Fiji software. Stomatal aperture was quantified as stomatal pore area from images acquired with a 20× objective. The pore of each stoma was outlined manually in Fiji and its area determined; 15 stomata were measured per leaf. For samples previously used for vein analysis, leaf halves were rehydrated through an ethanol series (90 %, 70 %, 50 %, 30 %, distilled water) before imprinting.

### Data visualization and statistical analysis

Data visualization and statistical analyses were performed in Python. Means were calculated from measurements with sample sizes as indicated in the respective figure legends. Error bars represent ± standard deviation (SD). Datasets with n ≥ 3 were analysed by one-way analysis of variance (ANOVA) at a confidence level of 95 %, followed by Tukey’s honestly significant difference (HSD) post-hoc test to generate compact letter displays. Final figures were assembled using Inkscape. Brightness and contrast adjustments of microscopy images were performed in ImageJ Fiji prior to figure assembly.

## Acknowledgements

We thank Lea Berg (University of Bern, Switzerland) for providing early access to the LiCOR R package Licornetics used to support stomatal kinetics data analysis. We also thank Brigitte Greb for her continuous support in all contexts. K.K. was supported by a doctoral fellowship of the Landesgraduiertenförderung of the state Baden-Württemberg. Work in T.G.’s group was furthermore supported by the CRC 1101 of the Deutsche Forschungsgemeinschaft (DFG) and the DFG project GR 2104/10-1. Work in M.T.R.’s group is supported by the Swiss National Science Foundation (SNSF; post-doc fellowship 224221 to A.S.B. and project grant 215019 to M.T.R.) and a Swiss Government Excellence Fellowship (2023.0256 to A.A.P.G.F.)

## Author contribution

K.K, M.T.R and T.G. designed the study. K.K, A.A.P.G.F., A.S.B, A.N, M.L, J.Z performed experiments. K.K and T.G. wrote the manuscript with input from all the authors.

