## Supplementary for "Vascular strigolactone signalling reduces plant water loss by restricting hydraulic conductance of xylem vessels"

### Supplementary Material

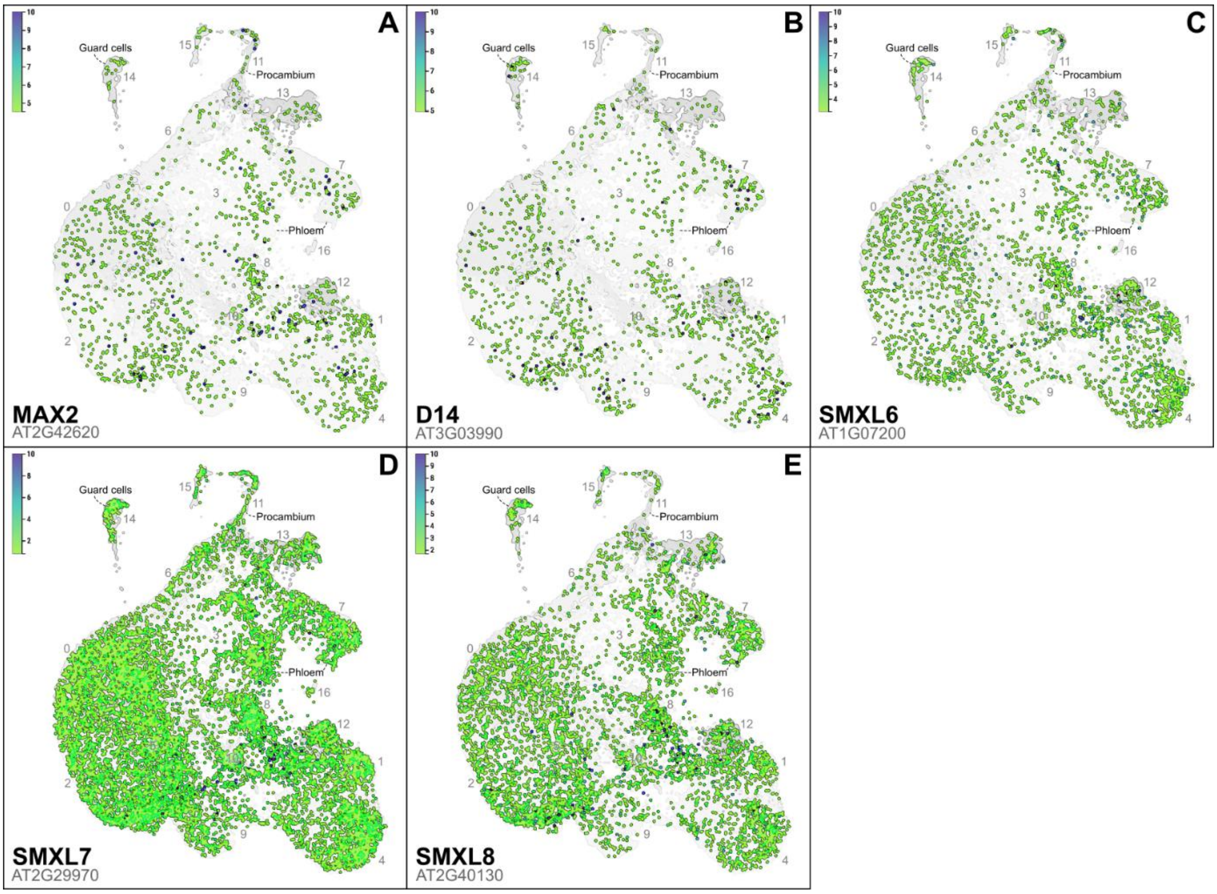


**Supplementary Figure S1: Core SL signalling components are broadly expressed across leaf tissue, including guard cells. (A-E)** Single-cell transcriptomic analysis of Arabidopsis rosette tissue (30-day-old plants) visualized as UMAP projections. Expression patterns of *MAX2* (*AT2G42620*, A), *D14* (*AT3G03990*, B), *SMXL6* (*AT1G07200*, C), *SMXL7* (*AT1G79430*, D), and *SMXL8* (*AT1G77200*, E) are shown across annotated cell populations. Each dot represents an individual cell and is coloured according to normalized transcript abundance (log scale). Data were obtained from the Neomorph single-cell expression atlas and demonstrate that core SL signalling components are present across multiple cell types, including guard cells.

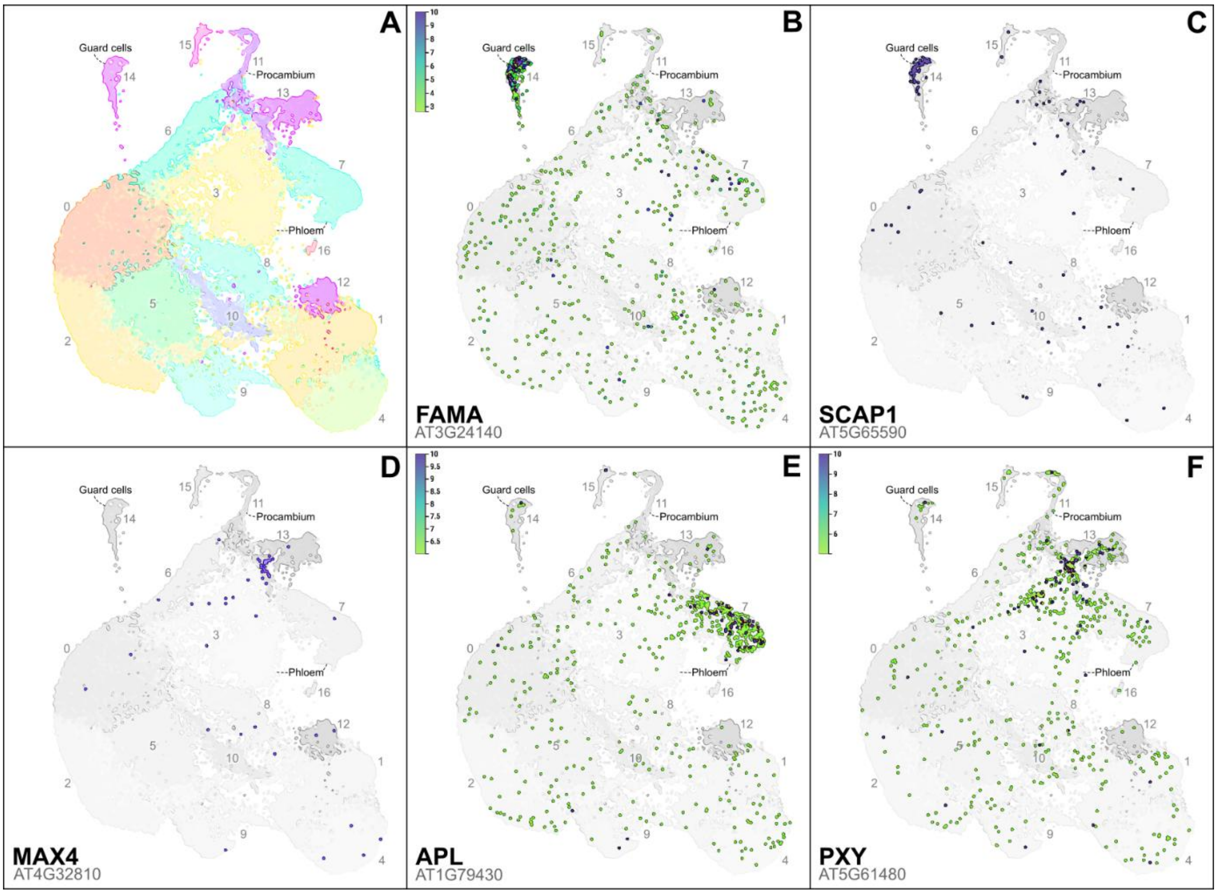


**Supplementary Figure S2: Cell type annotation and marker gene expression in Arabidopsis leaf single-cell transcriptomic data. (A-F)** UMAP visualization adapted from the Neomorph database. The top left panel shows cluster identities based on Lee et al. (2025), with cells coloured according to assigned clusters. Cluster annotation was performed using marker gene expression and projection to Procko et al. (2022). Clusters 0, 5, 6, 8, 10, 15, and 16 correspond to mesophyll cells. Clusters 1, 4, and 12 represent epidermal cells, with cluster 4 indicating dividing epidermal cells. Cluster 3 corresponds to vascular/phloem tissue, cluster 7 to companion cells, and cluster 11 to dividing procambium. Cluster 13 represents proliferating cells, while cluster 14 corresponds to guard cells. Clusters 2 and 9 remain unassigned. Each point represents an individual cell.

Marker gene expression highlights cell type identity: *FAMA* (*AT3G24140*, B) and *SCAP1* (*AT5G65590*, C) are enriched in guard cell clusters, *MAX4* (*AT4G32810*, D) is strongly expressed in vascular tissues, *APL* (*AT1G79430*, E) is enriched in phloem-associated clusters, and *PXY* (*AT5G61480*, F) shows elevated expression in vascular and procambial regions. Major cell types, including guard cells, procambium, and phloem, are indicated on the UMAP.

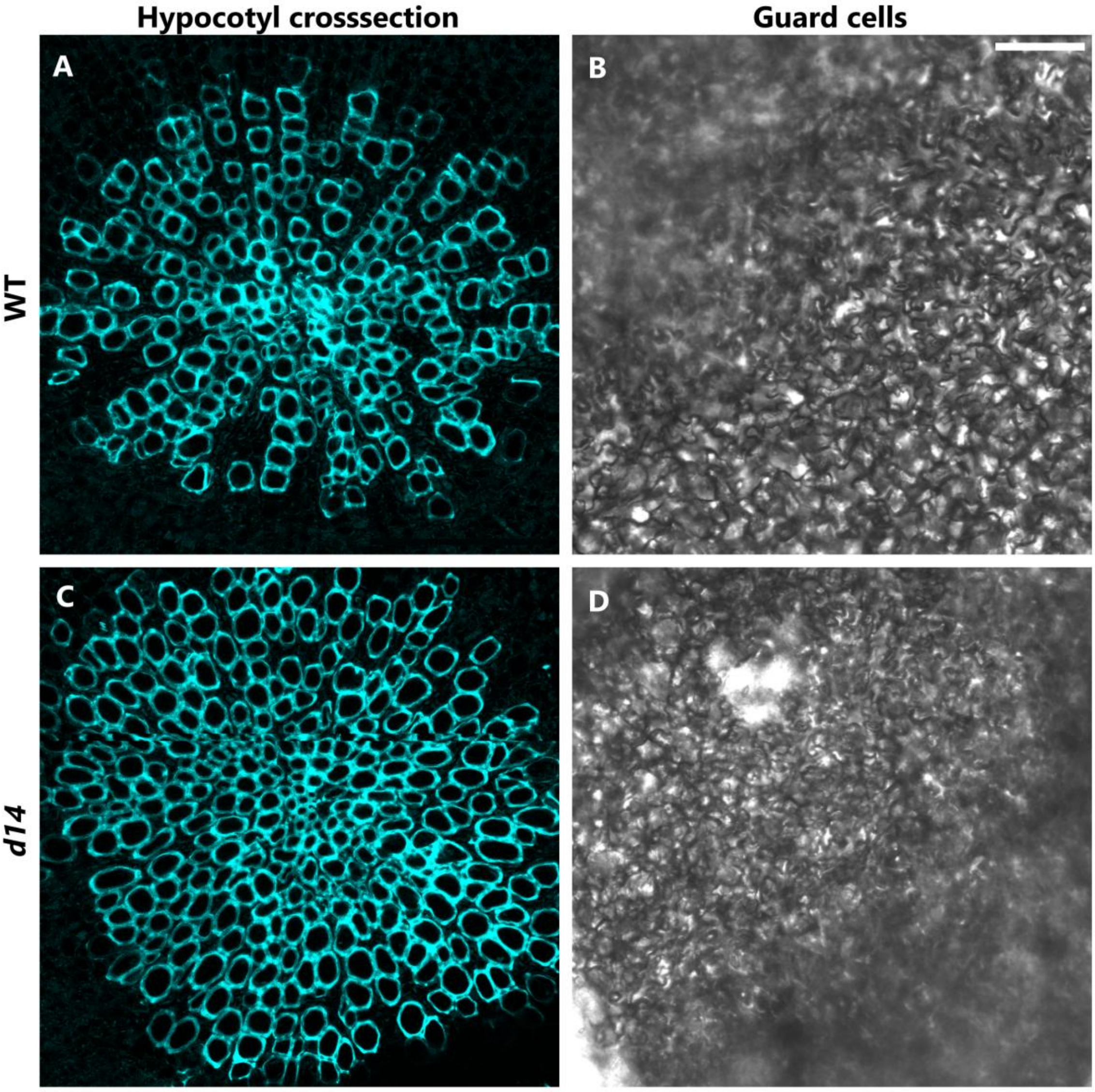


**Supplementary Figure S3: Absence of mVenus signal in non-transgenic control plants.** Confocal images of hypocotyl cross sections **(A, C)** and leaf epidermis **(B, D)** of wild type (WT; A, B) and *d14* mutant (C, D) plants without transgene. Images were acquired with the same settings as used for the mVenus reporter lines in Fig. 1 A–D and Fig. 2 A–D. Xylem cell walls in hypocotyl cross sections are counterstained with Basic Fuchsin (cyan). Leaf epidermis is shown in the transmitted-light channel to visualize cell outlines. No mVenus signal was detected in vascular tissue or guard cells of either genotype. The image in (C) was assembled from two adjacent image tiles; the horizontal discontinuity marks the stitching boundary. Scale bar: 50 µm.

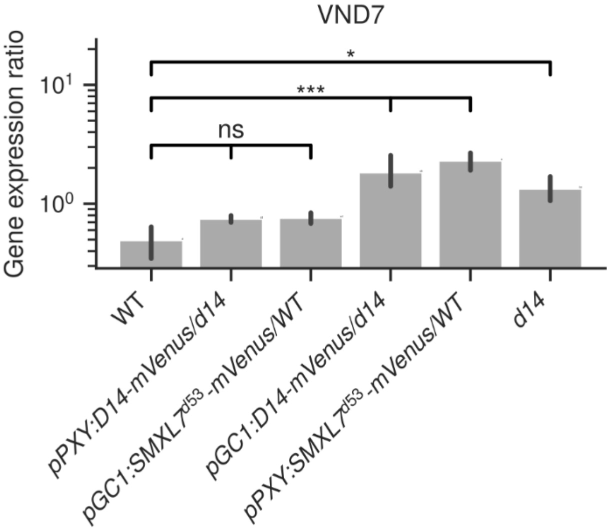


**Supplementary Figure S4: Correlation between VND7 expression and vessel abundance in hypocotyls of tissue-specific transgenic lines.** Relative *VND7* transcript levels were quantified in hypocotyl tissue of wild type (WT), *d14* mutant, *d14* complemented with *pGC1:D14-mVenus* or *pPXY:D14-mVenus* transgene, and wild type expressing *pPXY:SMXL7*$^{d53}$*-mVenus* or *pGC1:SMXL7*$^{d53}$*-mVenus* transgene. Transcript abundance was determined by RT–qPCR and normalized to Actin and Ubiquitin. Data are shown on a logarithmic scale as mean ± SD of $n = 4$ biological replicates. Statistical significance was assessed by pairwise comparison to wild type using Welch’s t-test. Asterisks indicate significant differences relative to WT (* $p < 0.05$, *** $p < 0.001$), and ns indicates no significant difference.

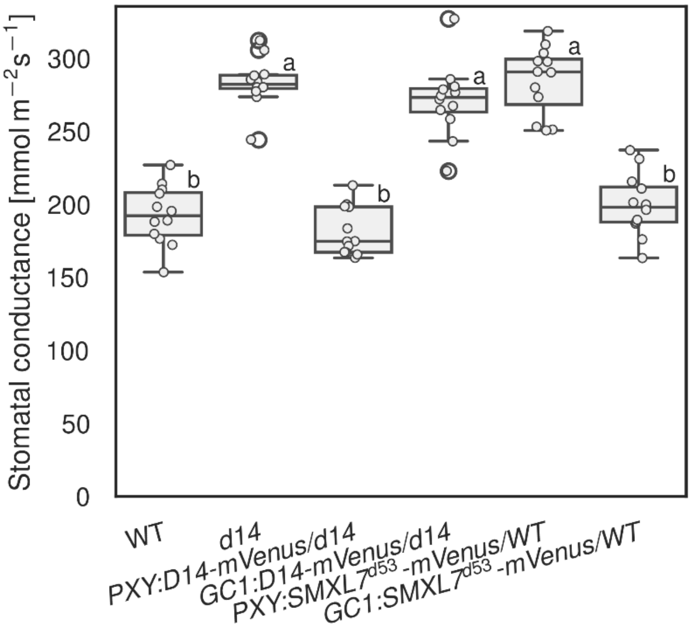


**Supplementary Figure S5: Independent validation of stomatal conductance differences using a SC-1 porometer.** Stomatal conductance was measured in wild type (WT), *d14* mutant, *d14* complemented with *pGC1:D14-mVenus* or *pPXY:D14-mVenus* transgene, and WT expressing *pPXY:*$SMXL7^{d53}$*-mVenus* or *pGC1:*$SMXL7^{d53}$*-mVenus* transgene. Measurements were performed using a SC-1 porometer to independently confirm trends observed with the LI-600 porometer in Fig. 3. Comparison of stomatal conductance of indicated genotypes under well-watered conditions ($n = 12$). Conductance was measured on three leaves per plant. The plot shows the average conductance of the three leaves per plant of three independent experiments. Statistical significance was assessed by one-way ANOVA followed by Tukey’s multiple comparison test. Different letters or asterisks indicate significant differences.

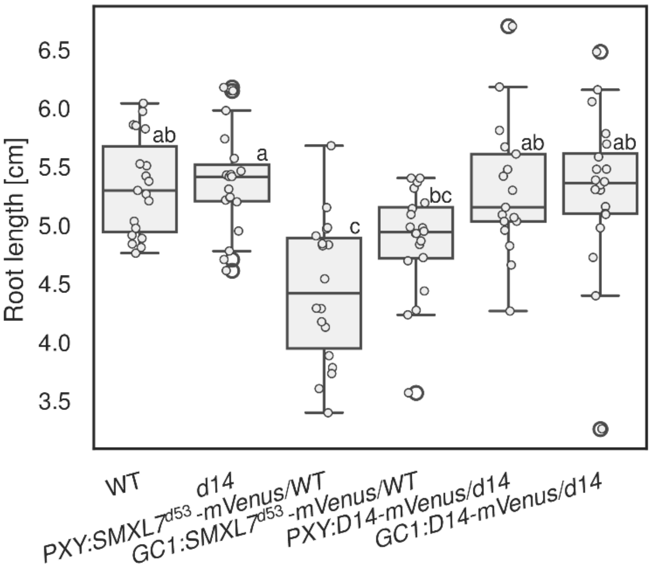


**Supplementary Figure S6**: **Root length comparison.** Primary root length was quantified in 10 D old wild type (WT), *d14* mutant, *d14* complemented with *pGC1:D14-mVenus* or *pPXY:D14-mVenus*, and WT expressing *pPXY:SMXL7*$^{d53}$*-mVenus* or *pGC1:SMXL7*$^{d53}$*-mVenus* transgene (n = 17-20). Data are presented as individual data points with boxplots indicating median and interquartile range. Statistical significance was assessed by one-way ANOVA followed by Tukey’s multiple comparison test. Different letters or asterisks indicate significant differences, whereas ns denotes no significant difference.

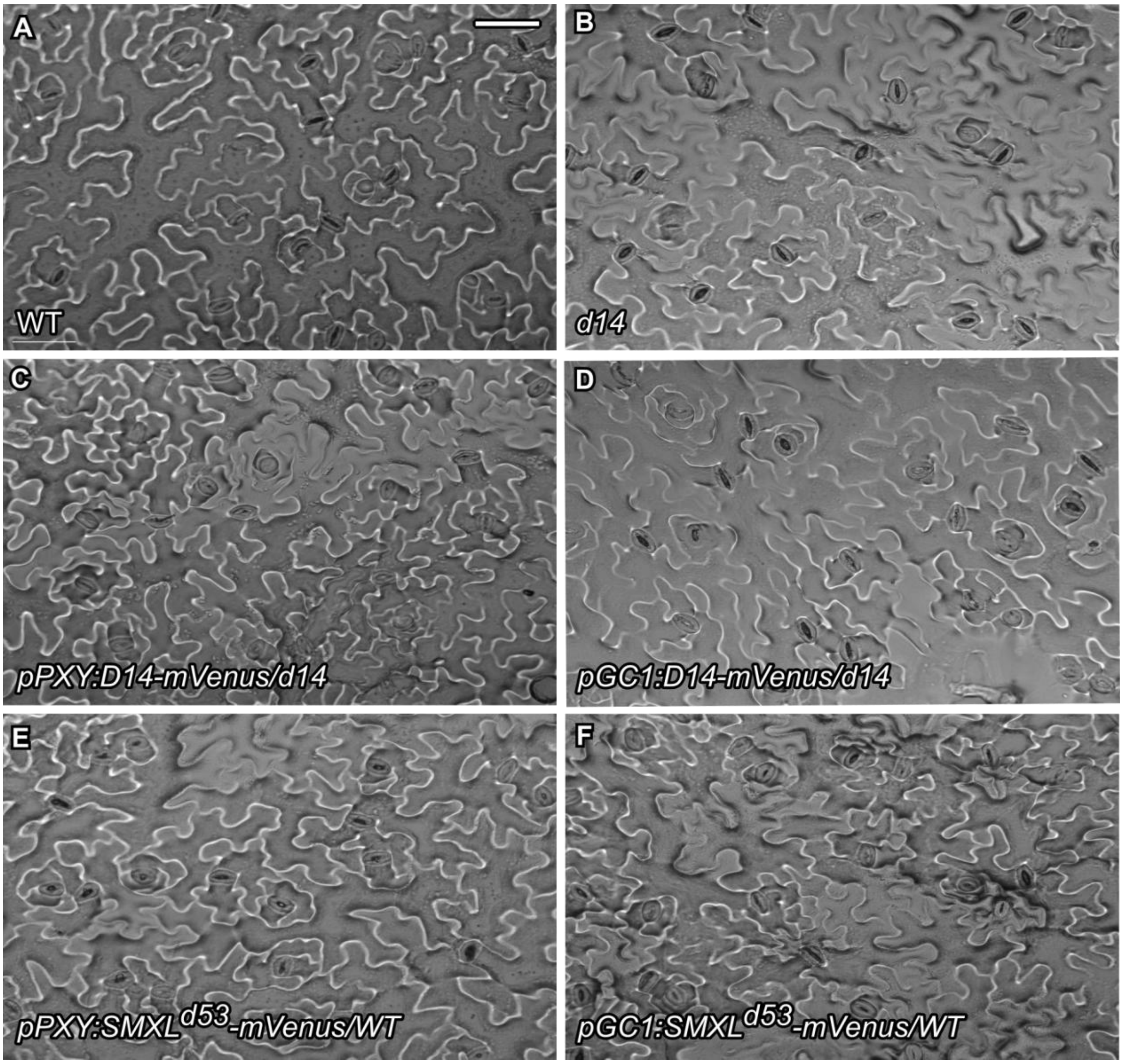


**Supplementary Figure S7: Representative photomicrographs of the abaxial leaf epidermis used for stomatal density quantification. (A-F)** wild type (WT, A), *d14* mutant (B), *d14* carrying a *pPXY:D14-mVenus* transgene (C) or a *pGC1:D14-mVenus* transgene (D), and wild type carrying *pPXY:SMXL7$^{d53}$-mVenus* (E) or *pGC1:SMXL7$^{d53}$-mVenus* transgenes (F). Images were acquired from a second glue imprint taken from the same leaves used for gas exchange measurements. Close-up images of individual stomata used for aperture quantification are shown in Supplementary Fig. S8. Scale bar indicates 50 µm.

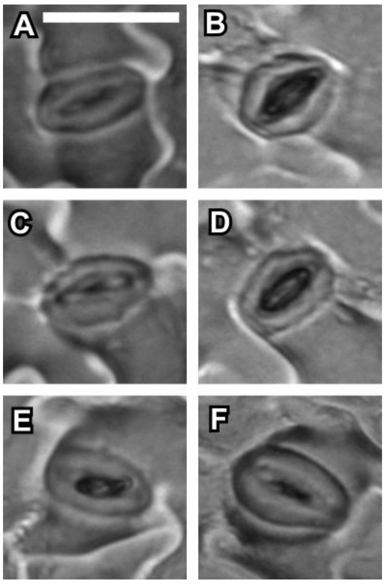


**Supplementary Figure S8: Representative images of individual stomata used for stomatal aperture quantification. (A-F)** Bright-field close-up images of stomata from abaxial leaf epidermal imprints of wild type (WT, A), *d14* mutant (B), *d14* carrying a *pPXY:D14-mVenus* transgene (C) or a *pGC1:D14-mVenus* transgene (D), and wild type carrying *pPXY:SMXL7*$^{d53}$*-mVenus* (E) or *pGC1:SMXL7*$^{d53}$*-mVenus* transgenes (F). Imprints were taken from the same leaves used for LI-6800 gas-exchange measurements and stomatal density quantification (Supplementary Fig. S7). Stomatal pore area was outlined manually in Fiji and is quantified in Fig. 3E. Scale bar: 10 µm.

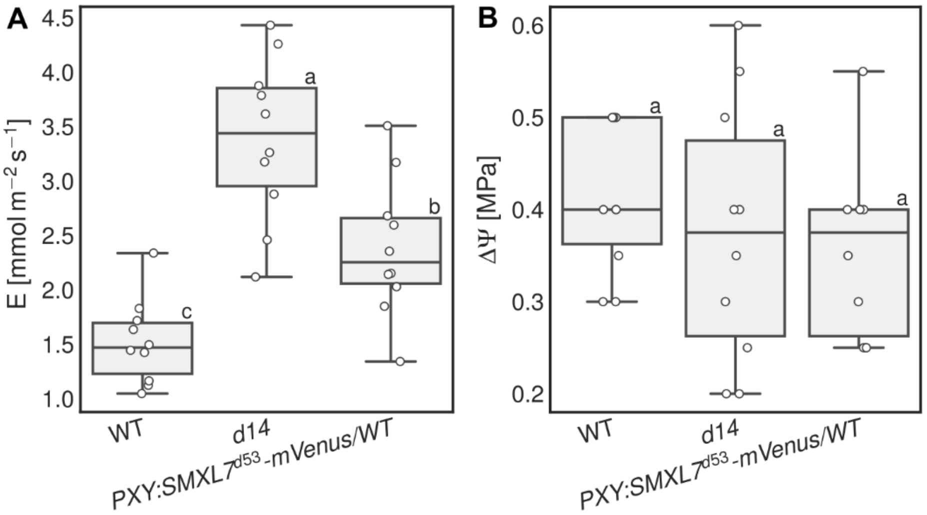


**Supplementary Figure S9. (A, B)** Transpiration (E) and leaf-to-air water potential gradient ($\Delta\Psi$) underlying $K_{leaf}$ calculations. Transpiration (E) and $\Delta\Psi$ were measured across indicated genotypes and are the basis for the calculation of leaf hydraulic conductance ($K_{leaf}$) presented in Fig. 4. Statistical significance was assessed by one-way ANOVA followed by Tukey’s multiple comparison test. Different letters or asterisks indicate significant differences.

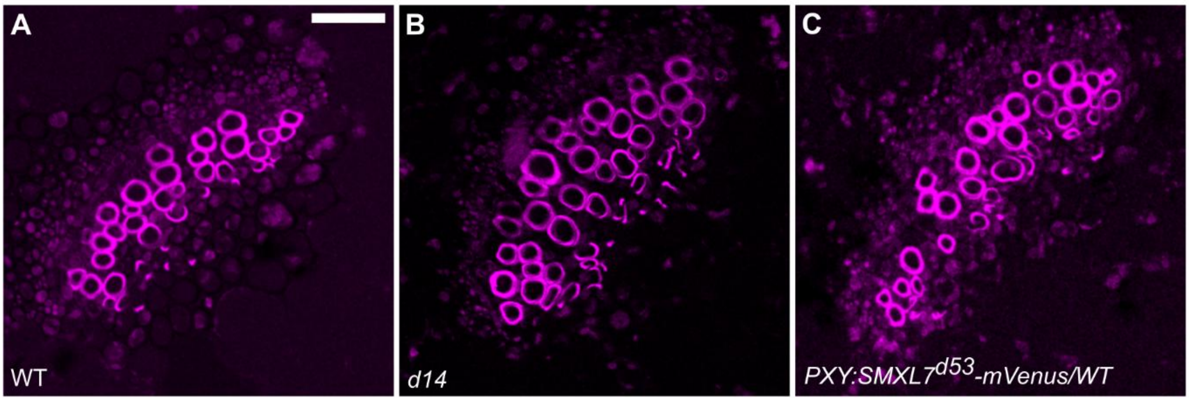


**Supplementary Figure S10**: **Xylem vessel structure in petiole cross sections.** Representative fluorescence images of petiole cross sections from wild type (WT) (A), *d14* mutant (B), and WT carrying *pPXY:SMXL7*$^{d53}$*-mVenus* transgene (C). Xylem vessel elements are visualized by Basic Fuchsin staining. Scale bar: 50 µm.

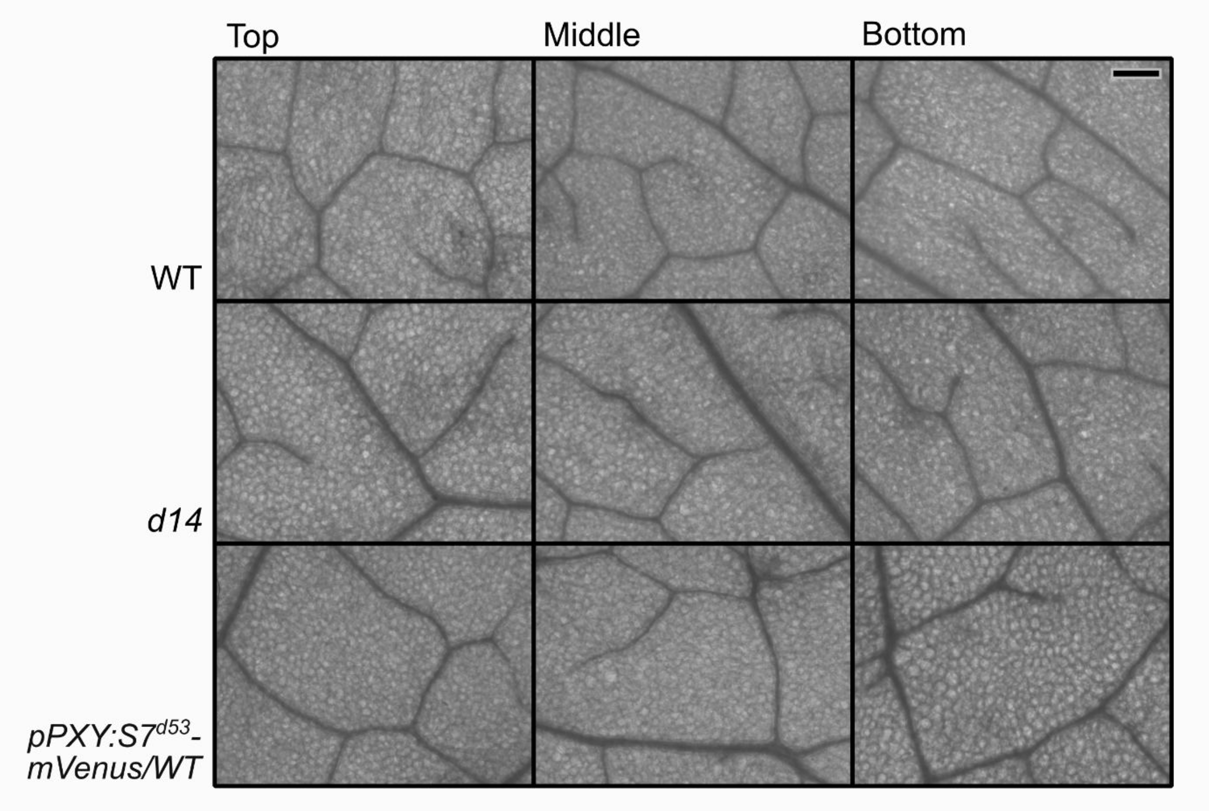


**Supplementary Figure S11: Leaf vein architecture used for vein length quantification.** Representative images of leaf vasculature in wild type (WT), *d14* mutant, and WT expressing *pPXY:SMXL7$^{d53}$-mVenus*. For each genotype, three fields of view were analysed from the bottom, middle, and top regions of the leaf to ensure representative quantification of total vein length, including both major and minor veins. These images served as the basis for vein length measurements. Scale bar: 250 µm.

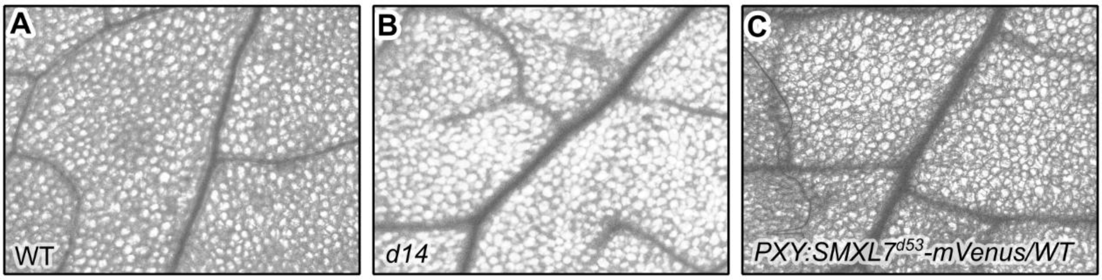


**Supplementary Figure S12: Second-order leaf vein architecture used for thickness quantification.** Representative images of second-order veins in leaves of wild type (WT) (A), *d14* mutant (B), and WT expressing *pPXY:SMXL7*$^{d53}$*-mVenus* transgene (C). These images served as the basis for vein width quantification shown in Fig. 4. Scale bar: 250 µm.

**Supplementary Table S1: Plasmids and entry modules used in this study**

| | | | | | | | |
|---|---|---|---|---|---|---|---|
| *pPXY:SMXL7*$^{d53}$ *-mVenus* | *pVL27* | *pGGB003* | *pJZ60* | *pGGC23* | *pVL07* | *pGGF001* | *pGGZ003* |
| *pGC1:SMXL7*$^{d53}$*-mVenus* | *pKK01* | *pGGB003* | *pJZ60* | *pGGC23* | *pGGE001* | *pGGF001* | *pGGZ003* |
| **Entry modules used in this study** | | | | | | | |
| **ID** | **Explanation** | | | | **Reference** | | |
| *pKK01* | *GC1* promoter in *pGGA* | | | | This study | | |
| *pJZ28* | *D14* CDS in *pGGC* | | | | Zhao et al. 2025 | | |
| *pJZ60* | *SMXL7*$^{d53}$ in pGGC | | | | Zhao et al. 2025 | | |
| *pVL07* | *PXY terminator* promoter in *pGGE* | | | | Schürholz et al. 2018 | | |
| *pVL27* | *PXY* promotor in pGGA | | | | Schürholz et al. 2018 | | |
| *pGGB003* | bdummy in *pGGB* | | | | Lampropoulos et al. 2013 | | |
| *pGGC23* | *mVenus* in *pGGD* | | | | Lampropoulos et al. 2013 | | |
| *pGGE001* | RBCS terminator in *pGGE* | | | | Lampropoulos et al. 2013 | | |
| *pGGF001* | Basta resistance in *pGGF* | | | | Lampropoulos et al. 2013 | | |
| *pGGZ003* | Destination vector | | | | Lampropoulos et al. 2013 | | |

#### Supplementary Table S2: Primers used in this study

| Aim | Target | Primer name | Primer sequence (5' → 3') | Reference |
|---|---|---|---|---|
| Genotyping | *d14-1* | WiscDsLoxHs137_07E_LP | AAGAATATGGCAAGTGCAAC | Waters et al. 2012 |
| | | WiscDsLoxHs137_07E_RP | GATGATTCCGATCATAGCG | |
| | *PXY:D14-mVenus* | PXY-D14_F | GGATCCTGTGAGTGACTGGG | this study |
| | | PXY-D14_R | GCATGGCGGACTTGAAGAAG | |
| | *GC1:D14-mVenus* | GC1-D14_F | GCGTCTGCGTTTCCTTCATC | this study |
| | | GC1-D14_R | TCTTGTAGTTGCCGTCGTCCT | |
| | $PXY{:}SMXL7^{d53}\text{-}mVenus$ | SMXL7d53_F | TGGCTTGCTCTTCTTGGACC | this study |
| | | SMXL7d53_R | TGGCGGATCTTGAAGTTGGC | |
| | | PXYS7_F | GGATCCTGTGAGTGACTGGG | this study |
| | | PXYS7_R | GCATGGCGGACTTGAAGAAG | |
| | $GC1{:}SMXL7^{d53}\text{-}mVenus$ | SMXL7d53_F | TGGCTTGCTCTTCTTGGACC | this study |
| | | SMXL7d53_R | TGGCGGATCTTGAAGTTGGC | |
| | | GC1S7_F | GCGTCTGCGTTTCCTTCATC | this study |
| | | GC1S7_R | TCTTGTAGTTGCCGTCGTCCT | |
| qPCR | *VND7* Expression | VND7_F | TTCGAAACGCAGTCGTATAATCC | Zhao et al., 2025 |
| | | VND7_R | ATTAGCTTCGACCTCATTATAGCTTTG | |
| Cloning | *pKK01* | GC1pro_F | AACAGGTCTCAACCTgagtaaagattcagtaacccg | Yang et al. 2008 |
| | | GC1pro_R | AACAGGTCTCATGTTatttcttgagtagtgattttgaag | |
| sequencing | Insert GreenGate entry modules | seq_GG1_for | GTTGTGTGGAATTGTGAGC | Lampropoulos et al. 2013 |
| | | seq_GG1_rev | GTTTTCCCAGTCACGACG | |
